# Towards reliable spiking neural networks: why trained SNNs do not transfer across temporal resolutions

**DOI:** 10.64898/2026.12.22.775987

**Authors:** Prakriti Parthasarathy, Thiago B. Burghi, Timothy O’Leary

## Abstract

Spiking neural networks (SNNs) are typically trained and simulated in discrete time at a fixed temporal resolution. For an SNN to run reliably on neuromorphic hardware, or serve as a valid biological model, its behaviour must be consistent across implementations and robust to refinements in the temporal resolution of simulation. We show that SNNs trained with surrogate gradients and backpropagation through time are adversely sensitive to the temporal resolution chosen at training, with recurrent architectures suffering the most. Across three widely used benchmarks, in both feedforward and recurrent architectures, networks trained at one time-step are less accurate when evaluated at another, even when time-step resolution is refined. We show how this arises from discretisation of leaky integrate-and-fire (LIF) models and from threshold non-linearities: because spike times are restricted to a discrete-time grid, networks trained at a given time-step can learn *dt*-specific inter-spike intervals that do not transfer across resolutions. We address this in specific cases, providing procedures for transforming SNN parameters and implementing exact discretisation. First, we derive a modified LIF model whose *sub-threshold* dynamics are preserved across compatible time-steps. Then, we show how the time-step affects training by analysing how the gradient and Hessian scale with *dt* refinement. Overall, our work shows that an SNN trained at a given time-step is fundamentally a distinct discrete-time system whose responses may not match those of the corresponding continuous-time model. Temporal discretisation is therefore a structural component of a trained SNN, not a detail of its simulation, and must be accounted for when networks are transferred across simulators and hardware.

## 1 Introduction

Spiking neural networks (SNNs) are biologically plausible computational models of the nervous system [1] and a paradigm for event-driven neuromorphic computing technology. Spiking activity in the brain is sparse in time and space, resulting in efficient signalling and computation. This regime promises significant energy savings over conventional artificial neural networks (ANNs) [2, 3]. Consequently, there is strong interest in developing efficient and reliable SNN architectures and training algorithms [4–7].

Advances in methods for optimising (training) SNNs, notably backpropagation through time (BPTT) with surrogate gradients (SG) [8–11], have achieved state-of-the-art performance on numerous benchmarks [9, 12–15]. However, SNNs and neuromorphic spiking hardware are yet to be implemented at scale, with questions surrounding their reliability. The gap between these advances and the lack of widespread SNN deployment can be explained in part by the fact that simulated networks may not faithfully translate to hardware, or even to alternative simulation environments [16–18].

Several factors likely account for discrepant SNN functionality across hardware and simulation. By assessing the behaviour of networks trained on one simulator and deployed on another, Pedersen et al. [16] observed differences in spiking dynamics that impacted performance on the trained task. This was attributed variously to platform-specific neuron models and discretisation choices, quantisation, and hardware non-determinism. How much each of these factors contributed, and whether they can be corrected, remains to be addressed.

In this work we focus on temporal discretisation, specifically on how the temporal resolution or simulation time-step *dt*, affects the dynamics of trained SNNs. This parameter is present in every clocked simulator and digital platform, and can be adjusted independently as a global parameter. Previous studies have investigated how *dt* affects spiking dynamics [17–24], and in deep learning frameworks, directly trained SNNs are known to generalise poorly when the number of simulation steps is changed at inference [25–27]. However, how the temporal resolution itself shapes learned network parameters at a fixed physical duration has not been examined.

Specifically, SNN training on fixed time-step simulators treats time as an index rather than as a physical quantity (Table S1). Consequently, *dt*-dependent factors are often absorbed into learned weights [5], with implementation details varying across platform-specific schemes [16, 28–30]. We show how this can make trained networks sensitive to changes in *dt* at deployment. In particular, refining *dt* does not result in closer approximation of the continuous-time dynamics of leaky integrate-and-fire (LIF) models on which SNNs are based, raising questions about the relevance of existing models of spiking computations to physical systems, including the brain. We then go on to show that even when network parameters are correctly adjusted for the discretisation time-step, additional implementation issues may still arise in timing-dependent tasks. We offer suggestions for paths toward resolving these.

Our contribution is fourfold: First, we establish that SG-trained SNNs are distinct, *dt*-specific discrete systems whose behaviour does not transfer across temporal resolutions. This holds across rate-based, event-based, and spike-time encodings and in both feedforward and recurrent architectures (Section 2.1).

Second, using standard sampled-data systems theory [20, 31–33], we demonstrate how different inputs in the LIF update equations must be rescaled and delayed to ensure exact *dt*-invariance in the sub-threshold regime, and facilitate robust transfer of SNN behaviour across temporal discretisations. Appropriate rescaling is necessary but not sufficient for *dt*-invariance: while it can allow feedforward SNNs to preserve performance across resolutions, the behaviour of recurrent spiking networks cannot be reconciled completely (Section 2.2).

Third, we highlight that significant *dt*-dependent effects persist despite appropriate rescaling in recurrent SNNs because spikes are generated and propagated on the discrete time grid. In clocked simulations, a neuron can emit at most one spike per time-step, and a recurrent spike reaches its target only at the following time-step. Both these constraints are set by *dt*, so refining the time-step allows neurons to fire more often and recurrent activity to propagate faster in a given duration of physical time. As a result, identical input produces divergent spike patterns and higher firing rates in recurrent networks, which no change to the sub-threshold dynamics can reconcile (Section 2.3).

Fourth, we rigorously demonstrate how stability properties of the BPTT dynamics may cause training difficulties at finer resolutions: decreasing *dt* worsens the effect of exploding gradients (as defined by [34]), resulting in increasingly ill-conditioned loss landscapes (Section 2.4). Lastly, we discuss why these effects are rarely reported, and their implications.

## 2 Results

Intuitively, if the time-step of a discrete-time SNN becomes too large, its dynamics will eventually depart from both those obtained with finer steps and those of the underlying continuous-time integrate-and-fire network. Standard practice entails choosing a time-step that is sufficiently fine to avoid severe signal undersampling or obvious simulation artefacts. Our results deal with a far less intuitive and more problematic situation: SNN dynamics may diverge even when transferred across relatively fine sampling resolutions. As a result, trained SNNs may show discrepancies in dynamics and performance when deployed at finer temporal resolution.

Part of this problem is due to platform-dependent inconsistencies in integrating SNN dynamics. A discrete-time LIF update has a leak term that decays the membrane potential at every step, an input term for each incoming spike, and a constant bias term. Each of these terms can depend on *dt*, and widely used platforms differ in which of them do and how. In snnTorch’s leaky neurons [5] and in Spyx [30], the leak is a dimensionless decay factor, and the output of the preceding linear layer, including its bias if enabled, is added once per step, so the time-step does not appear at all. Rockpool [28] computes its decay factors from *dt*, but adds input spikes and the neuron bias once per step without *dt*-dependent scaling. Norse [29] integrates the membrane with forward-Euler, so the leak and the constant term are scaled by *dt/τ*_*m*_, while input spikes are added without *dt* scaling. The NIR reference model [16] also uses forward-Euler, and scales the leak, the constant term and the input by *dt/τ*_*m*_.

The same underlying continuous-time model is therefore discretised under different assumptions on each platform. Each choice introduces its own *dt*-dependent error, and because the choices differ, these errors differ across platforms and across time-steps within a platform. None of these works report how *dt* affects a trained network. In the following sections we first show the consequence for networks trained at one time-step and evaluated at another (Section 2.1), then derive where each *dt*-dependence comes from and how the terms must be scaled for the sub-threshold dynamics to agree across time-steps (Section 2.2).

We illustrate our findings on benchmark problems defined with rate-based (MNIST [35]) and temporal (Randman [36], SHD [37]) spike train encodings. All simulations use networks of LIF neurons with a single fully connected hidden layer: 100 neurons for rate MNIST and Randman, 256 for SHD. Networks are either feedforward or recurrent, with recurrent connections within the hidden layer. They are trained with SG descent and BPTT, with parameters updated using Adam [38], and every condition is repeated across 5 random seeds. Loss is formulated as a per-step loss on the output membrane potential, and classification is done by the output membrane summed over the trial. The coarse and fine time-steps are 1ms and 0.1ms for rate MNIST and Randman, and 10ms and 1ms for SHD. Full details are given in Section 4.

### 2.1 Common implementations of spiking neural networks trained at one time-step do not transfer to another

To elucidate the *dt*-dependency of a trained network, we first employ standard LIF layers with exponential decay and instantaneous current-based synapses, given by

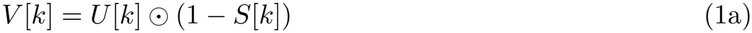

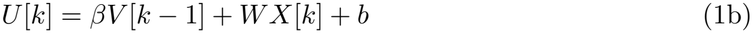

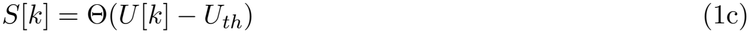

for *k* ≥ 0 and initial condition *V* [−1] = 0. Here, 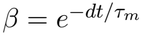 is the membrane decay constant, *X*[*k*] ∈ {0, 1} is the layer input (the input spike train for the hidden layer, and the hidden layer spike train for the output layer), *W* is the afferent weight matrix, and *b* is a bias vector. *S*[*k*] is the spike indicator signal, with Θ the (element-wise) Heaviside function and *U*_*th*_ the threshold. We refer to a network employing the layer model (1) as a *standard SNN*. This iterative form, in which the membrane potential is multiplied by a decay factor, incoming spikes are added through the weights without *dt*-dependent scaling, and a bias is added once per time-step, is the one introduced for direct training with backpropagation through time [9, 39] and adopted by much subsequent work [12, 40–42]. It is also the default neuron model of widely used frameworks, including snnTorch’s Leaky and RLeaky neurons [5] and Spyx [30], and corresponds to Rockpool’s synapse-free LIF neuron [28] in the limit of a vanishing synaptic time constant. While these implementations differ in the reset mechanism (reset to zero or subtraction of the threshold), the *dt*-dependence that we analyse is common to all of them.

Fig. 1 illustrates the result of training a standard SNN at time-step *dt*, freezing its parameters, and deploying it at a different time-step *dt*^′^ (Fig. 1A). We consider two cases, which differ by how the input is encoded at deployment.

**Figure 1:**
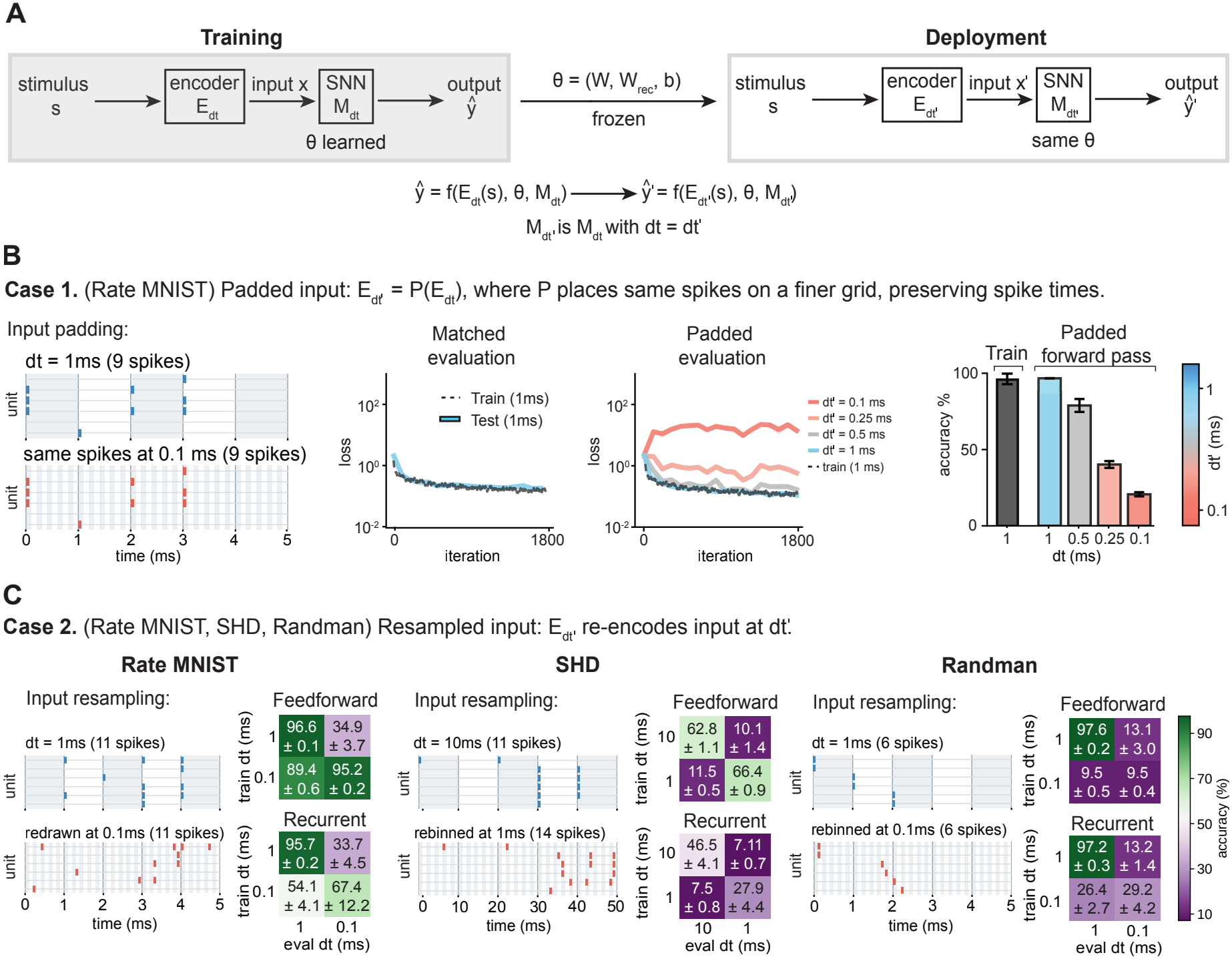
Spiking neural networks trained at one time-step do not transfer to another. (A) General setup. Training: a spiking network *M*_*dt*_ is trained using surrogate gradient descent and backpropagation through time on a classification task where some stimulus *s* is encoded at time-step *dt* by some dataset-dependent encoding scheme *E*_*dt*_ and passed into the network to give output ŷ. Deployment: post training, the learned parameters *θ* (a collection of the feedforward weights *W*, recurrent weights *W*_*rec*_, and biases *b*) are then frozen and used in a network defined with a new time-step *dt*^′^. This network model *M*_*dt*′_ is evaluated on held-out test data encoded at *dt*^′^, giving ŷ ′. **(B)** Case 1, padded input. A feedforward network trained on rate MNIST at *dt* = 1*ms* is evaluated on the same input spikes placed on a finer grid *E*_*dt*′_ = *P* (*E*_*dt*_), so input spike times and counts are identical at every *dt*^′^. Left: input spikes for one sample at 1*ms* (top, blue) and padded onto a 0.1*ms* grid (bottom, red). Middle: test loss per time-step evolution over training, evaluated at matched time-step, and with padded input at time-step *dt*^′^ ∈{0.1, 0.25, 0.5, 1} *ms*. The dashed line is the training loss. Right: final accuracy at *dt* and all values of *dt*^′^. **(C)** Case 2, re-sampled input. Feedforward and recurrent SNNs are trained on three different datasets- rate MNIST, SHD and Randman. Here, *dt* and *dt*^′^ each take a coarse and a fine value. Left of each dataset: input spikes for one sample, encoded at the coarse training time-step (top, blue) and re-encoded at the fine evaluation time-step (bottom, red); shaded columns mark time-bins. Rate MNIST- Poisson spikes at 1*ms*, re-drawn at 0.1*ms* from the same pixel rates. SHD- events binned at 10*ms* and re-binned at 1*ms*. Randman- spike times binned at 1*ms*, and re-binned at 0.1*ms*. Right of each dataset: test accuracy % of feedforward (top) and recurrent (bottom) networks trained at each time-step (rows) and evaluated at each time-step (columns). Diagonal cells show matched-*dt* evaluation, off-diagonal cells show cross-*dt* evaluation. Values are mean ± SEM over seeds.

In Case 1 (Fig. 1B, padded input), the input was held fixed. A feedforward standard SNN was trained on rate MNIST at *dt* = 1*ms*. The network was then deployed at *dt*^′^ ∈ {0.1, 0.25, 0.5, 1}*ms*, where the input spike trains were placed unchanged on a finer grid, with empty intervening time-steps. In other words, the finer spike trains were padded with zeros. Every input spike time and count was therefore identical, and the network was evaluated on the same stimulus at all resolutions. Under matched evaluation (*dt* = *dt*^′^ = 1*ms*), the test loss tracked training loss throughout. Under padded evaluation, its test loss increased with the refinement of the grid, and its accuracy fell monotonically. At *dt*^′^ = 0.1*ms* the loss per time-step was more than an order of magnitude above the matched loss. Because the input was unchanged, this failure cannot be attributed to how the stimulus is encoded; instead, changing *dt* changes the network itself. Section 2.2 identifies which part of the network is responsible.

Case 2 (Fig. 1C, re-sampled input) illustrates how the network would be deployed at a new resolution in practice: the stimulus is re-encoded at *dt*^′^. We trained networks on three datasets spanning the two most common input encodings in SNN literature [5, 16]: rate-coding (rate MNIST [35]) and spike-time coding (Randman [36]), together with event-based input (SHD [37]). For each dataset, both feedforward and recurrent architectures were trained at a coarse and a fine *dt* and evaluated at both. The result is a 2 × 2 matrix for each network, whose diagonal entries are the conventional matched-resolution evaluation and whose off-diagonal entries measure transfer, as defined by cross-*dt* evaluation.

We found that matched-resolution training was itself *dt*-dependent, and unevenly so. Part of this effect is due to how the bias is treated (Section 2.2) and part of it is due to the grid constraints on spiking (Section 2.4). A network’s own training resolution therefore determines what it can learn, before any cross-resolution transfer arises.

Transfer between resolutions failed more severely: every network that trained lost accuracy when evaluated at another time-step. In effect, the parameters of a trained SNN are jointly optimised for the training *dt*’s forward pass and do not necessarily transfer under altered temporal resolution.

### 2.2 Appropriate scaling and input delays make sub-threshold dynamics *dt*-invariant across compatible resolutions

We have established that changing *dt* induces a transformation in SNN dynamics, which is evident in inconsistent task performance across resolutions, even when the input spike times are preserved. To expose why this happens, we consider how terms of the discrete LIF update depend on *dt*, revealing how these need to be transformed to ensure sub-threshold dynamics are preserved across compatible resolutions.

#### 2.2.1 Sub-threshold dynamics: general discretisation and scaling factors

In the sub-threshold regime (*S*[*k*] ≡ 0), the standard SNN layer (1) is meant to discretise the continuous leaky membrane

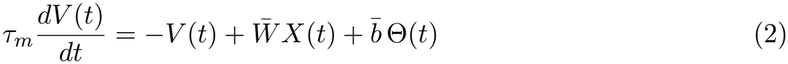

defined for *t* ≥ 0 and initial condition *V* (0^−^) = 0. Here, *V* (*t*) is the membrane potential, *τ*_*m*_ is the membrane time constant, *X*(*t*) is the synaptic input, 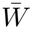 is the synaptic weight matrix, and 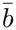 is a constant bias current. Recall Θ(*t*) is the Heaviside function, so that Θ(*t*) = 0 for *t <* 0 and Θ(*t*) = 1 for *t >* 0; while its use in (2) seems redundant, its explicit appearance is important for the discretisation argument that follows.

Discretisation of the sub-threshold membrane (2) may introduce a *dt*-dependent factor in 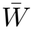, 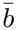, or both. In fact, any discretisation of the (linear time-invariant) model (2) has the form

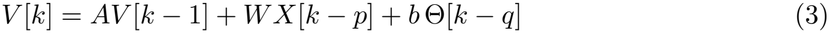

which is defined for integer *k* ≥ 0, *p* ∈ {0, 1}, *q* ∈ {0, 1}, and initial condition *V* [−1] = 0. Here, with some abuse of notation, we have used Θ[*k*] to denote the discrete-time unit step function, such that Θ[*k*] = 0 for *k <* 0 and Θ[*k*] = 1 for *k* ≥ 0. Notice that the values of *p* and *q* determine whether the input and the constant bias enter the discretised model with a delay (*p* = 1 or *q* = 1) or without a delay (*p* = 0 or *q* = 0); the standard SNN (1) is defined with *p* = *q* = 0.

While *V* [*k*] and *X*[*k*] in (3) are understood to occur at time *t* = *kdt*, it is well known that there is no single choice of *A* and *W* that provides an exact equivalence *V* [*k*] = *V* (*kdt*) for all possible inputs *X*(*t*) in the continuous-time dynamics (2). For this reason, it is common to consider discretisation schemes ensuring *V* [*k*] = *V* (*kdt*) with respect to particular *classes* of input, that is, *input invariance* [31, 32]. The input class determines how the input must be rescaled when the discretisation resolution changes. The key to pursuing *dt*-invariance in SNNs is to treat not only the spike train, but also the bias term, as an input in the voltage dynamics.

#### 2.2.2 Spike train rescaling

We start by considering the spike train input, and momentarily ignore the bias terms in (2) and (3). In practice, SNNs are defined with one of three different discretisation schemes, corresponding to different *dt*-dependent matrices *A* and *W* in (3).

*Impulse-invariant* discretisation (IID) is perhaps the most natural scheme: it assumes *X*(*t*) is a train of delayed Dirac impulses occurring at integer multiples of *dt*. It yields

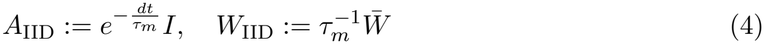

such that, with *p* = 0, we have *V* [*k*] = *V* (*kdt*) in (2)-(3) for any *X*(*t*) satisfying the impulse train assumption. Notice that the weight rescaling is *dt*-independent; since the constant *τ*_*m*_ can be absorbed in the weights as part of training, this scheme is employed in the standard SNN (1). *Step-invariant* discretisation (SID), also called *zero-order hold*, assumes instead that the components of *X*(*t*) remain constant on every interval *kdt* ≤ *t <* (*k* + 1)*dt*; this characterization is equivalent to a train of delayed steps. The scheme yields

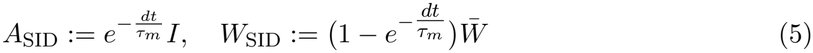

such that, with *p* = 1, we have *V* [*k*] = *V* (*kdt*) in (2)-(3) for any *X*(*t*) satisfying the step train assumption. Forward-Euler discretisation (FED) is a first-order approximation of SID, and gives

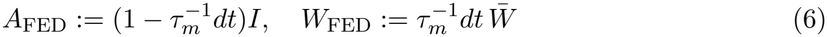

which does not guarantee input invariance between continuous- and discrete-time dynamics. Despite the fact that SID is derived with a train of step functions rather than a train of impulsive spikes, both SID- and FED-derived scaling factors are common in the literature [13, 29, 36, 43]. For completeness, we derive the three schemes above in Appendix B, and illustrate them in Fig. S1.

#### 2.2.3 Bias rescaling and delay

In practice, the bias is usually left unscaled, corresponding to 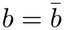 in (2)-(3). Of the platforms documented by Pedersen et al. [16], the NIR reference model and Norse [29] scale the constant term by *dt/τ*_*m*_. The SpiNNaker2 converter [44] for current-based LIF neurons chooses its bias so that the bias-driven membrane converges to the same value as in NIR, noting that the integration of the bias ‘is not exact’ (see [16], Supplementary Material). snnTorch [5] and Spyx [30] add the bias (if enabled) of the preceding linear layer once per time-step, and Rockpool [28] and Xylo [45] add a neuron bias once per time-step, all without *dt*-dependent scaling. Such a bias is specific to the time-step at which it was learned. To our knowledge, the consequence of this for trained networks has not been examined.

From the previous section, it should be clear that because the bias appears as a step function in the continuous dynamics (2), to achieve input invariance the discrete-time bias should be rescaled according to

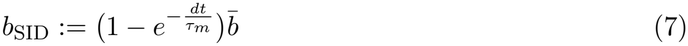

while the *A* matrix ensuring bias-invariance should be chosen as *A*_SID_ in (5).

Ignoring the spike train input momentarily, (7) ensures that the bias-driven voltage satisfies *V* [*k*] = *V* (*kdt*) for the systems (2)-(3) as long as *q* = 1. Hence the standard SNN (1), like most SNNs in the literature, is not bias-invariant, as it does not scale the bias as in (7). Furthermore, it should be stressed that even when using (7), *for a bias-invariant discretisation, the discrete-time bias must be applied with a delay of one time-step*, i.e. *q* = 1 in (3). In fact, with *q* = 0, as in (1), the bias-driven voltage satisfies instead *V* [*k*] = *V* ((*k* + 1)*dt*), and input invariance is lost (Appendix C). To our knowledge, existing frameworks invariably apply the bias from the first simulation time-step, corresponding to *q* = 0 in the general formulation.

The bias rescaling above has an intuitive interpretation. Notice that with *A* = exp(−*dt/τ*_*m*_)*I*, and ignoring the input *X*[*k*], the particular solution of (3) for *q* = 1 is given by

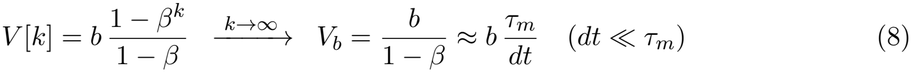

where we recall *β* = exp(−*dt/τ*_*m*_). Thus refining *dt* delivers a bias-dependent contribution to the membrane potential at a proportionately increased frequency, leading to a steady-state membrane offset that scales approximately inversely with the time-step. The step-invariant discretisation factor in *b*_SID_ also corrects for this discrepancy in steady-state.

When the SID factor is not used, this offset affects training, as gradients flow through a neuron only when its membrane is near the threshold. Since the Heaviside function has zero derivative almost everywhere, its derivative during SG training is replaced in the backward pass by that of a smooth surrogate [8], which is largest at threshold and falls rapidly as |*U* − *U*_*th*_| grows. As the bias is typically initialised symmetrically about zero [46], a neuron receiving no input is driven towards ±|*b*|*/*(1 − *β*) (Fig. 2A). At a fine time-step this places the membrane far from threshold on either side, often too far for an appreciable surrogate derivative to flow through the network: units with negative bias are silenced and those with positive bias fire continuously. Surrogate-gradient training is most effective when neurons operate in a fluctuation-driven regime near threshold [47, 48]; in the standard SNN, refining *dt* often moves neurons out of this regime through the bias alone.

**Figure 2:**
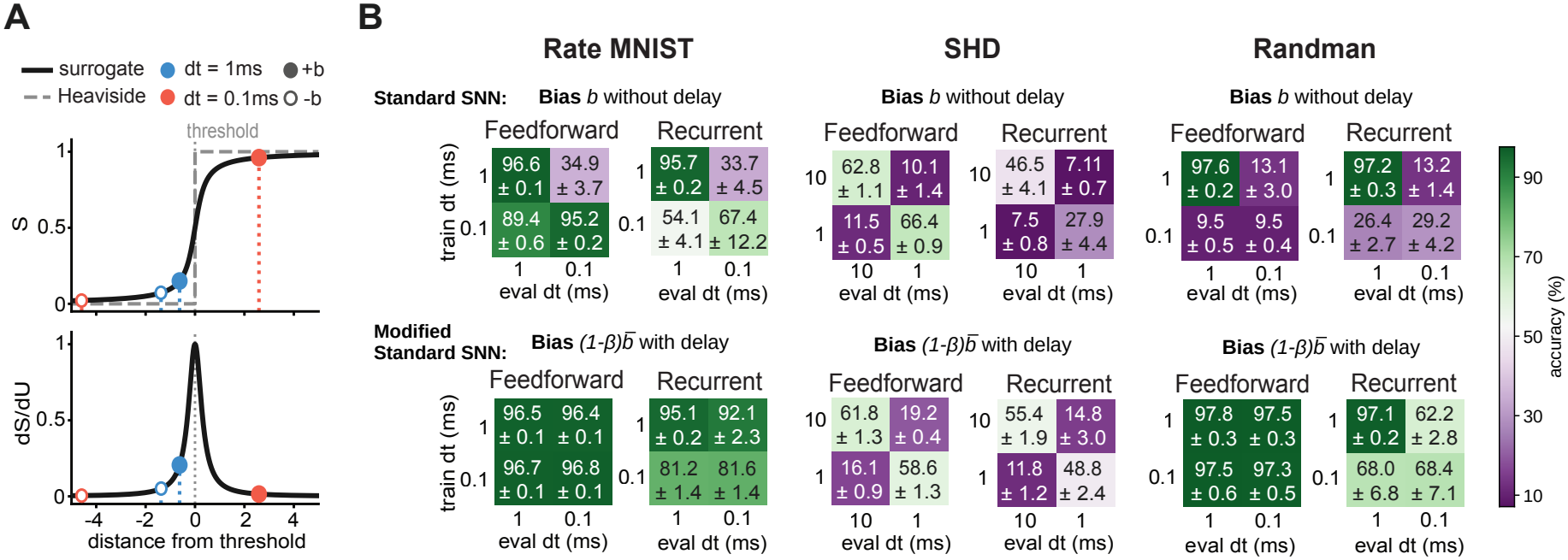
The bias must be scaled and delayed to ensure *dt*-invariant sub-threshold dynamics. **(A)** Effect of the bias term on a hidden neuron receiving no input. Top: the Heaviside spike function and the surrogate function ATan plotted against distance from threshold. Bottom: the arctangent surrogate derivative *dS/dU*. Dots mark where the bias alone places the membrane at a steady state *b/* (1− *β*), for a bias of +*b* (filled) and −*b* (open), at the initialisation bound 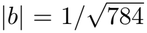, at *dt* = 1 ms (blue) and *dt* = 0.1 ms (red). For +*b* at *dt* = 0.1*ms*, the effect of threshold crossing is ignored for simplicity. **(B)** Test accuracy % of feedforward and recurrent networks on rate MNIST, SHD, and Randman, trained at each time-step (rows) and evaluated at each time-step (columns). Top: standard SNN (1) (as in Fig. 1C), where bias *b* is applied without delay. Bottom: modified standard SNN (9), in which the bias is scaled by (1 − *β*) and applied with a one-step delay. Input is encoded at the evaluation time-step as in Fig. 1C. Values are mean ± SEM over seeds.

#### 2.2.4 Combining spike train and bias rescaling for *dt*-invariance

By linearity of the sub-threshold dynamics, and using the fact that *A*_IID_ = *A*_SID_, it follows that the IID weight matrix scaling (4) and the SID bias vector scaling (7), along with the appropriate choices of *p* = 0 and *q* = 1, ensure input invariance in the discretised dynamics (3), with respect to an impulse train input *X*(*t*) and the step function input Θ(*t*) of the continuous dynamics (2). The continuous-discrete input invariance, in turn, allows us to deduce that (3) is *dt*-invariant in the following sense: for any *dt*^′^ = *dt/r*, with *r* a positive integer, and any spike train *X*(*t*) whose impulses occur at integer multiples of *dt*, we have *V*_*dt*_[*k*] = *V*_*dt*′_ [*rk*] = *V* (*rkdt*^′^). This invariance holds for units with 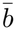 below threshold, which is the case for most units in our trained networks. A unit with 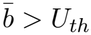 reaches threshold from its bias alone, and contributes to divergence in spike timings even when the sub-threshold bias parameter is scaled and delayed appropriately.

Hence a modified version of the standard SNN, which is *dt*-invariant in the above sense in the sub-threshold regime, can be obtained by replacing (1b) by

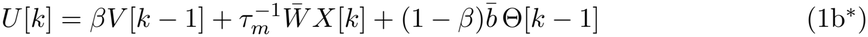

with 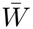 and 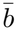 the trainable parameters. In practice, 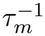, which is not *dt*-dependent, can be absorbed into 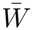 for the purposes of training.

Henceforth, we call the SNN with layer dynamics given by (1a), (1b^∗^), and (1c), the *modified* standard SNN. For clarity, the combined equations are reproduced as (9) in Methods. Fig. 2 compares the standard SNN (1) with the modified standard SNN as defined above. For feedforward rate MNIST, while matched (diagonal) performance was stable in both versions of the SNN, cross-resolution (off-diagonal) performance was recovered only in the modified network. Its recurrent counterpart did not show *dt*-invariant matched performance, but transferred performance improved in the modified standard SNN (see Section 2.3).

For SHD, while feedforward matched-*dt* performance was comparable at both resolutions (as for rate-coded input), cross-*dt* performance was not, and further, was not recovered with the modified standard SNN. This is because re-binning alters the input itself (Fig. 1C, SHD). In recurrent SHD, only the modified standard SNN narrowed the gap between matched performance at the two resolutions, with neither version reaching usable cross-*dt* performance.

Finally, the effect of scaling and delaying the bias was most severe in Randman: with the standard SNN the fine-resolution feedforward network did not train at all. Rescaling and delaying the bias in the modified standard SNN restored performance completely. In recurrent Randman, the modified standard SNN improved matched accuracy at the fine resolution, as well as transfer between resolutions, but both remained below the performance at coarse *dt*. Rescaling and delaying the bias thus enables *dt*-robust implementation in feedforward networks when input re-encoding preserves spike counts. This is not true for recurrent networks: dynamics and performance depend on *dt* even in the modified standard SNN.

In summary, altering the temporal resolution of an SNN can affect both input, due to sampling, and internal dynamics, due to parameter scaling and choice of input delays. SNNs can and should be deployed with appropriate rescaling and input delays that ensure continuous-discrete input invariance. This is, however, necessary but not sufficient: recurrent networks still fail to transfer once the sub-threshold dynamics are matched, which we examine next.

### 2.3 Spikes cannot be reliably aligned across temporal discretisations

In the modified standard SNN (reproduced in Methods), sub-threshold dynamics are identical at every compatible resolution, yet recurrent networks still showed *dt* sensitivity (Fig. 2B). We now investigate the source of this sensitivity.

In fixed time-step/clock-driven SNN implementations, spike timings are aligned to a temporal grid, and threshold conditions are only checked at grid points. The timings of threshold-crossing events may therefore remain approximate even when the sub-threshold state update is computed exactly [19, 21, 23].

To isolate this effect independently of any changes in input, we repeated the padded evaluation of Case 1 (Section 2.1) for every dataset and architecture, now for the modified standard SNN. Networks trained at the coarse time-step were evaluated twice on the same test samples: at the coarse time-step, and at the fine time-step with input spikes padded onto the finer grid. The input to both evaluations was therefore identical, so any difference between the two runs must arise from the network dynamics. We found that feedforward networks preserved their accuracy at the fine time-step, whereas recurrent networks did not (Fig. 3A). To find where the two runs diverge, we first compared the hidden membrane potentials directly (Fig. 3C), and then compared the network’s activity between the two runs with five measures:

- the van Rossum distance [49] between the hidden-layer spike trains (that is, the distance between spike trains smoothed with an exponential kernel) (Fig. 3D);
- the distance between output membrane traces (Fig. 3E);
- the fraction of the coarse-run hidden spikes that have a match in the fine run (Fig. 3F);
- the ratio of the hidden spike counts between the two runs (Fig. 3G);
- the fraction of test samples whose prediction changes (Fig. 3H).

**Figure 3:**
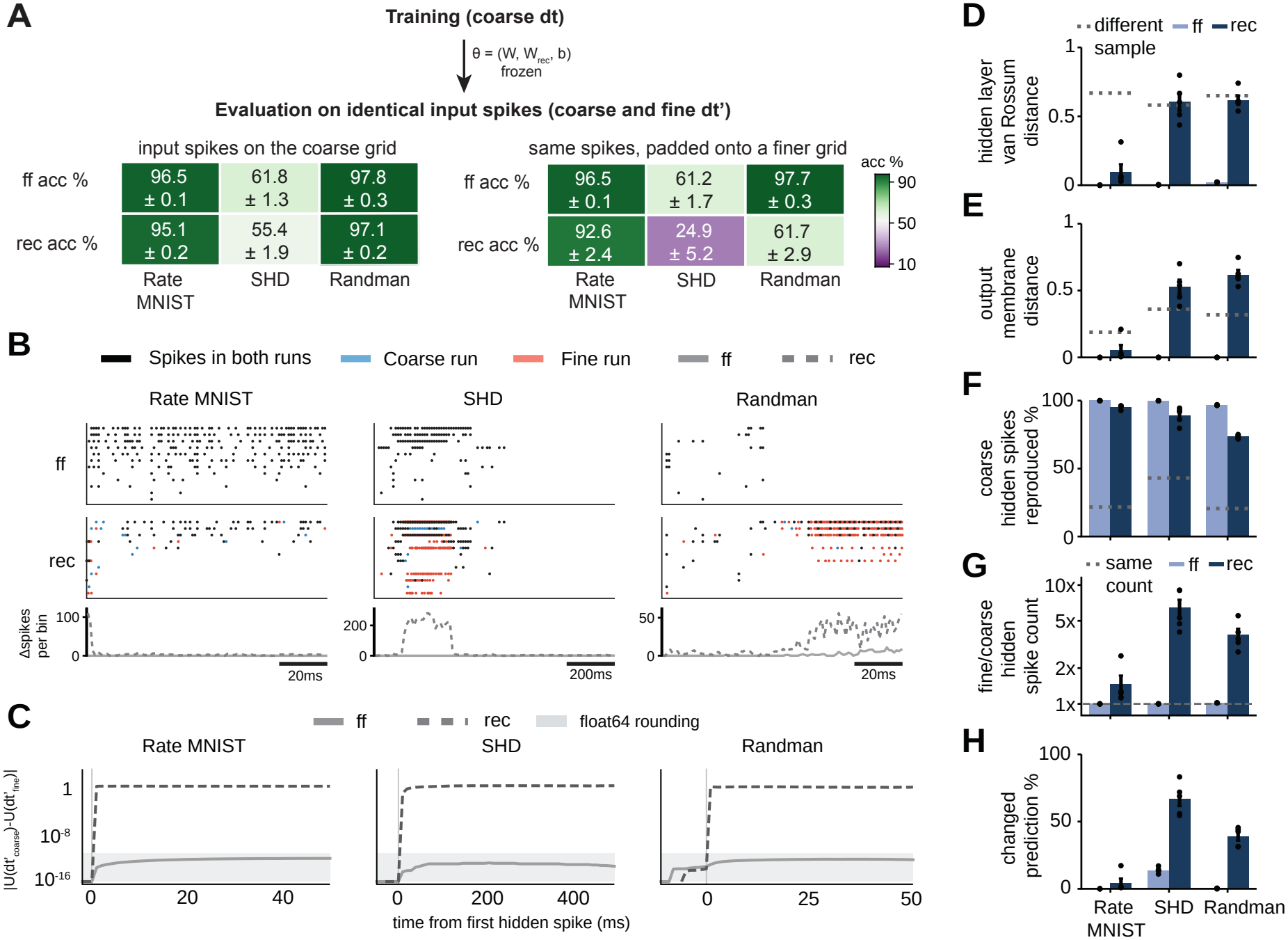
SNNs produce different spike patterns across time-steps. Feedforward and recurrent modified standard SNNs, Eq. (9), trained at the coarse time-step, are evaluated on the same test samples at the coarse time-step and at the fine time-step, with the input spike trains padded onto the finer grid so that input spike times are identical in both runs. Bars show mean ± SEM over seeds; dots show individual seeds. **(A)** Parameters learned at the coarse time-step are frozen and the network is evaluated on identical input spikes at the coarse (left) and fine (right) time-step. Test accuracy (mean ± SEM over seeds) for feedforward and recurrent networks on each dataset. **(B)** Hidden-layer spikes over the whole trial for one random test sample: feedforward (top) and recurrent (middle); the same sample is shown for both architectures. Black marks the spikes present in both runs, within one coarse time-step; blue marks spikes only in the coarse run; red marks spikes only in the fine run. Bottom: absolute difference in hidden spike count per coarse time-step between the two runs, summed over hidden neurons, for the feedforward (solid) and recurrent (dashed) network. **(C)** Absolute difference between the hidden membrane potentials before reset at the two time-steps. Lines show the median over test samples of the maximum over hidden neurons with 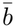 below threshold, for the feedforward (solid) and recurrent (dashed) network, computed in float64. The grey band marks float64 rounding error. **(D)** Normalised van Rossum distance between hidden-layer spike trains at the two time-steps (0 identical, 1 no overlap). Dotted lines mark the distance between two different test samples at the coarse time-step. **(E)** Normalised distance between output membrane traces at the two time-steps. Dotted lines as in (D). **(F)** Percentage of hidden spikes at the coarse time-step that have a matching spike in the fine run, within one coarse time-step. Dotted lines mark the same measure between two different test samples. **(G)** Ratio of the total number of hidden spikes at the fine time-step to that at the coarse time-step. The dashed line marks an equal count. **(H)** Percentage of test samples whose predicted class differs between the two evaluations.

With identical input, feedforward modified standard SNNs produced almost identical hidden and output activity at both time-steps. Nearly every hidden spike occurred in both runs (Fig. 3B, top row), and their hidden membrane potentials agreed to machine precision for the whole trial (Fig. 3C). This follows from the sub-threshold invariance of Section 2.2.4. In a feedforward network, input can only be updated at the coarse time-step, when the padded input spike is received. Between two spikes, the fine-resolution membrane only decays towards 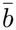 and, for units with 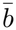 below threshold, cannot cross the threshold. Each neuron therefore fires at the same coarse steps in both runs. Consequently, the hidden layer van Rossum distances and output membrane distances were close to zero (Fig. 3D-E), nearly all coarse hidden spikes were reproduced at the fine time-step (Fig. 3F), the hidden spike count was unchanged (Fig. 3G) and predictions were largely preserved (Fig. 3H).

Recurrent networks behaved differently. Their hidden membranes agreed only until the first hidden spike and differed by almost one order immediately afterwards (Fig. 3C). The divergence after the first hidden spike is consistent with the known sensitivity of recurrent spiking networks to single-spike perturbations, observed both in simulation and *in-vivo* [50], and with the known errors that arise in clocked simulations when spikes can only occur at multiples of the time-step [17, 21, 23].

Before the first spike there is no recurrent input and the network is effectively feedforward; after that spike, recurrent input reaches its target one fine time-step later instead of one coarse time-step later. As a result, fine resolution runs contained extra spikes that were absent in coarse run and also often missed spikes that the coarse run contained (Fig. 3B, middle row). Moreover, at a fine resolution, a unit can fire more than once per coarse time-step, and its spikes can propagate faster. The recurrent delay and the minimum inter-spike interval are both bounded only by the time-step, so both shrink with *dt* (Appendix E).

Rate MNIST, whose rate-coded input does not depend on precise spike timing, showed the smallest effect: spike differences were concentrated at stimulus onset (Fig. 3B, bottom row), with most coarse spikes reproduced. In SHD the differences lasted for the duration of the stimulus, and in Randman they persisted until the end of the trial. Hidden activity in recurrent networks diverged up to the level of two unrelated samples for both SHD and Randman (Fig. 3D), and this divergence persisted in the output layer (Fig. 3E). As a result, fewer coarse spikes were reproduced at the fine time-step while the fine run fired many extra spikes, and the predicted class changed for several test samples (Fig. 3F-H). Hidden-layer firing rates and ISIs for all datasets and input encoding schemes are given in Appendix E.

Refining the time-step therefore drives a recurrent network out of the regime it was trained in, even with identical input and *dt*-invariant sub-threshold dynamics for compatible resolutions. Beyond degrading accuracy, this can introduce a direct cost on event-driven neuromorphic hardware, where energy consumption grows with the number of spikes [2, 3].

### 2.4 Impact of *dt* on gradients and training efficiency

So far we have asked whether a network trained at one time-step transfers to another. In this section, we show that the *dt*-dependent grid constraints of Section 2.3 also affect training and what the network learns at a given resolution. We compared the dynamics of modified standard SNNs (Methods) trained and evaluated at the same time-step, coarse or fine, for every dataset and architecture (Fig. 4).

**Figure 4:**
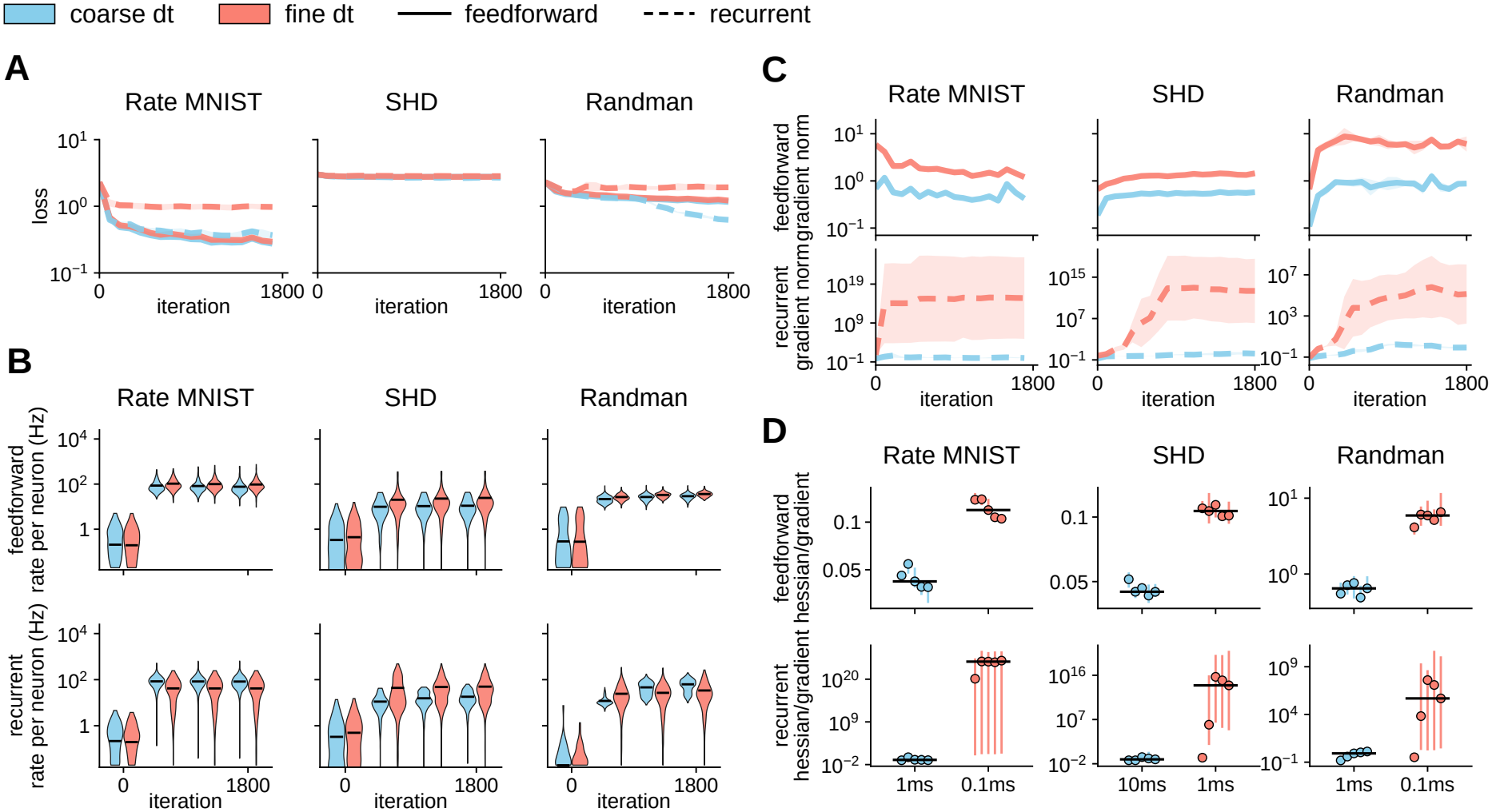
Networks are harder to optimise at fine resolution. Feedforward and recurrent modified standard SNNs (Methods), trained and evaluated at the same time-step: coarse (blue, 1*ms*, or 10*ms* for SHD) or fine (red, 0.1*ms*, or 1*ms* for SHD). **(A)** Test cross-entropy loss per time-step over training, divided by the number of time-steps *N*. Solid lines are feedforward and dashed lines are recurrent. Shading shows standard deviation over seeds. **(B)** Hidden-layer firing rate per neuron over training, pooled over seeds, for feedforward (top) and recurrent (bottom) networks. Black lines mark the mean over all neurons; violins show active neurons only. **(C)** Gradient norm ||∂*L/*∂*θ*||, divided by the number of time-steps *N*, over all parameters, evaluated every hundred iterations. Lines show the geometric mean over seeds and shading shows the geometric standard deviation. **(D)** Distribution of the Hessian norm lower bound ||*Hv*||, divided by ||∂*L/*∂*θ*||, along random unit directions *v* in parameter space, at five points over training. Each dot is a point in training, with the whiskers showing range over seeds and the black bar showing the median over the five points. Top: feedforward; bottom: recurrent.

After adjusting for the number of time-steps summed by the loss, the test loss of feedforward networks and of recurrent SHD was the same at both time-steps (Fig. 4A). For recurrent rate MNIST and Randman it was higher at the fine time-step, in line with their lower matched accuracy (Fig. 2B). Training with a naively scaled loss to account for finer *dt* did not change accuracy or transfer (Appendix D, Fig. S3).

A mechanism explaining this discrepancy can be found in the fact that during training, the time-step also changes the (surrogate) gradients. In BPTT, the classification errors are propagated backwards in time and integrated over the trial to yield the gradient. The size and direction of the gradients depend on how the errors are added; gradients may shrink or grow too fast as errors are backpropagated, resulting in vanishing and exploding gradients, respectively, that hamper training [34, 51]. The BPTT dynamics depend on *dt*, and fundamentally differ in feedforward and recurrent networks; for a rigorous derivation in this context, see Appendix G.

To empirically investigate the *dt*-dependence of surrogate gradients in trained SNNs, we measured the gradient norm ||∂*L/*∂*θ*|| over all parameters evaluated over successive iterations of training for each network and seed (see Section 4.5 for computational details), plotted with the same 1*/N* correction as the loss. The gradient norm of feedforward networks was larger at the fine time-step in all three datasets, and it remained steady over training and across seeds (Fig. 4C, top). The *dt*-dependence of gradients in recurrent networks was much more drastic. The gradient norm for recurrent networks at the fine time-step exceeded that of the coarse time-step by many orders of magnitude and varied significantly between seeds. At the coarse time-step, the recurrent gradient norm stayed comparable to that of feedforward networks (Fig. 4C, bottom).

The large discrepancy in the effect of *dt* refinement for training feedforward and recurrent SNNs can be explained from the point of view of stability of BPTT dynamics (Appendix G). As demonstrated in Appendix G.3, for fixed *dt*, the feedforward backward pass is input-to-state stable: bounded classification errors give bounded backpropagated errors, and the contribution of an individual error decays exponentially over sufficiently long backward intervals; this results in reasonably well-behaved gradients. This stability property accounts for the moderate effect of *dt* refinement in the feedforward case shown in Fig. 4C. However, this property does not rule out possible large transients in backpropagating errors, which arise from the coupling between the layers. Appendix G.3 also shows that, over a fixed physical time interval, backpropagating gradients may be transiently amplified with gain of order 1*/dt*. Hence while ill-conditioned loss landscapes may still occur for feedforward networks, the problem is mitigated by the input-to-state stability of backpropagating errors. In Appendix G.4, we demonstrate that recurrence may destroy this stability property, which is in line with previous work on exploding gradients [34]. However, we also show that destabilisation of the backward pass is conditioned on the value of *dt*: even with the weights held fixed, the same mode of the backward dynamics can decay at a coarse time-step and grow exponentially at a finer one. This *dt*-dependent amplification is consistent with the large gradient norms observed at fine resolution in Fig. 4C.

The efficiency of any gradient-based optimisation algorithm also depends on the curvature of the loss, represented by its Hessian *H*, across the parameter space [52]. If *H* is large relative to the gradient, the gradient is a poor estimate of how the loss changes away from a specific parameter point. We computed lower bounds of the spectral norm ∥*Hv*∥ ≤ ∥*H*∥ along random directions *v* in parameter space, at five points over training for each network and seed, and divided it by the gradient norm at that point (Section 4.5) [52, 53]. Notice this ratio is unaffected by rescaling the loss, so it does not simply reflect the larger number of loss terms at the fine time-step. The ratio was larger at the fine resolution for every network (Fig. 4D). The loss landscape around the solution is therefore sharper relative to its gradient at the fine resolution, even when the network reaches the same accuracy (Fig. 2B).

The hidden activity shows the consequence of the grid effects on the network dynamics (Fig. 4B). In feedforward networks, hidden-layer firing rates increased at the fine resolution as input spikes landed closer together (Appendix E). In recurrent networks, this change was much larger in datasets depending on spike-time-based classification, reflecting the consequences of recurrent amplification (Section 2.3) during learning. Overall, the grid properties that make networks diverge at deployment also make them harder to train at a finer resolution.

Finally, we also asked whether the choice of objective is responsible for these training difficulties at fine *dt*. Replacing the per-step loss with a single cross-entropy on the time-averaged output membrane potential [36] did not remove the difficulty of training SNNs at the fine resolution (Appendix F, Fig. S5). Recurrent networks still reached lower accuracy at fine time-step, and the curvature relative to the gradient was still larger at the fine resolution in every case. Hence, the network’s dependence on the time-step it was trained at does not come from the choice of loss.

## 3 Discussion

Temporal discretisation is not a neutral implementation detail, but a crucial determinant of how, and whether, surrogate-gradient-trained SNNs learn. A network discretised at a given *dt* is optimised specifically to the dynamics and parameters learned at that resolution, making it a *dt*-dependent discrete system. This dependence on *dt* has two sources. The first lies in the sub-threshold dynamics, where the input and the bias terms can be scaled and delayed to become *dt*-invariant across compatible resolutions. The second lies in how spikes are generated and propagated on a discrete grid—the recurrent delay and minimum inter-spike interval are both one time-step, so they change with *dt*, and no modifications in the sub-threshold dynamics compensates for them. This second factor results in higher firing rates and harder optimisation as *dt* is refined, and cannot be resolved by scaling or appropriate delays.

### 3.1 Why this issue has not been fully addressed in SNN research

While it is well known that an overly coarse *dt* can impact accuracy [18, 19], or worse, introduce artefacts [17], it is less intuitive that a finer *dt* can result in inconsistent dynamics. This, along with time-step sensitivity more generally, may be overlooked for a number of reasons:

- Temporal resolution is often chosen based on available computational resources, where the finest practical resolution is difficult to refine further (Table S1).
- SNNs are often implemented purely in simulation, avoiding the need to interface in real-time with physical, time-varying signals, biological neural signals, or be realised in neuromorphic hardware. Simulation, unlike the physical world, allows time to be scaled arbitrarily.
- Networks are typically trained and evaluated at the same time resolution: matched-resolution training and testing can look reasonable even if transfer fails (Fig. 1).
- Bias integration: whether the bias is added in the first time-step, or a time-step later within a trial makes no visible difference when a network is trained and run at a single *dt*. The difference only appears when the same network is evaluated at two different time-steps and its results are compared (Fig. S2).
- Many studies use high input rates, often 200-1000 Hz, in an effort to approximate a near-continuous rate-based signal (Table S3). Without effort to exploit sparse spiking, the resulting high firing rates may mask *dt* sensitivity.
- Implementation choices, like the scale of the surrogate derivative, can change what is reported [36, 47, 54]. Further, the readout used to measure accuracy can change reported performance by tens of percentage points. For datasets like Randman, whether the network trains at all depends on the choice of surrogate function.

Despite these obstacles to recognising and addressing time-step sensitivity, these issues do show up in practice: when networks are exported between simulators, or mapped onto clocked neuromorphic hardware, or run on real-time signals, the deployment platform imposes a time-step that need not match training [27, 55, 56]. Even within simulation studies that tackle the same task, results obtained at different time resolutions are not directly comparable. For example, for the SHD task, published time-steps span 0.5-10 ms (Table S2).

### 3.2 Relation to previous work

The dependence of spiking simulations on the time-step led to efforts to implement exact integration of sub-threshold dynamics [20] and to spike times resolved off the grid [19, 21–23]. Our results show that the same issues exist in trained networks, but are amplified by the discretisation being absorbed into the learned parameters, so the trained SNN is specific to its time-step even when its sub-threshold dynamics are integrated exactly. A closely related effect was reported for neural ordinary differential equations by Ott et al. [57], who showed that the performance of models trained with a coarse solver degrades when evaluated with a more accurate one, and Krishnapriyan et al. [58] proposed a convergence test for whether a learned model represents continuous dynamics at all. By this criterion, the standard SNN does not represent a continuous-time model.

More broadly, our findings also help interpret [16]: with everything but the time-step held fixed, we find a similar divergence across discretisations, and identify three causes: unscaled weights and biases, biases without delay, and grid-bound spike generation. Our results are also consistent with their findings that recurrent networks are affected the most.

These issues share a common mathematical root. Spiking neurons are naturally described as *hybrid* systems, i.e. continuously evolving differential equations with discrete events (spikes) [16, 19]. However, in most simulation frameworks and clock-driven hardware, SNN dynamics are bound to a *discrete*-time grid, and each platform discretises the same continuous-time dynamics under its own assumptions, inducing approximation errors specific to the chosen discretisation choices, grid, and hardware constraints.

### 3.3 Broader significance

The discretisation sensitivity we characterise speaks to several research communities.

For neuromorphic engineering, it impacts reproducibility. Neuromorphic hardware is usually designed around the specific neural computation it implements [59, 60], making it difficult to extract clear, generalisable implementations [61]. As a result, while several spike-based algorithms have been developed over the past decade, these frameworks are rarely applicable beyond their subdomain within neuromorphic computing [16]. Consequently, network dynamics and behaviour can be inconsistent across simulators even when trained on the same task. Indeed, quantitative results and their qualitative interpretation have been shown to depend on the simulation strategy used, varying across tools as discrete neural dynamics are calibrated to the specifics of a simulator [16, 19, 21–23], highlighting the need for a standardised SNN specification across neuromorphic systems [62]. Our results show that such a specification must include the time-step, as a network’s parameters and its time-step together define the trained system, and the time-step is one specific axis along which otherwise equivalent networks diverge.

For computational neuroscience, it affects the use of SNNs as models of neural circuits. A network trained at a given *dt* comes to rely on spike coincidences that exist only in its own time grid. On the other hand, biological circuits achieve reliable computation despite substantial spike timing variability, and they do so not through individual-spike precision but through population redundancy and temporal integration [50, 63]. Conclusions about computation drawn from a trained SNN should therefore be checked for robustness to the time-step before they are attributed to the network rather than to its discrete-time grid.

Furthermore, biological neurons in the cortex typically fire well below 50 Hz [64], and neuromorphic hardware is most energy efficient when operating with sparse, low firing rates [3, 61], whereas SG-trained SNNs often operate at much higher rates (Table S3). This creates a fundamental gap between the operating regime of SG-trained SNNs and the desired, dilute regime of neuromorphic systems and the biological neural systems that we wish to mimic.

### 3.4 Limitations and future directions

We close by highlighting limitations of our work and promising directions for future research on this topic.

In all cases we considered only current-based LIF neurons, trained with surrogate gradient descent and BPTT, on three datasets spanning the major encoding schemes in SNNs. Despite these being common modelling choices and popular benchmarks, they do not cover all possible implementations and applications of SNNs. While we provide supplementary analysis on alternative discretisations of current-based LIF models (Appendix B), studying these effects in conductance-based LIF models, and alternative neuron models [65–68] may be of interest.

Hardware tests would complement our analysis. Testing *dt* robustness on neuromorphic hardware would illustrate how further constraints like quantisation and fixed clock rates interact with the effects and partial remedies we have put forward.

On a theoretical level, we believe a promising future direction lies in formulating SNNs as hybrid systems. This offers a route to networks whose computation does not depend on the time-step. Event-based training methods that compute exact gradients with respect to spike times [54, 69, 70] point in this direction. Combining them with grid-independent deployment is a natural next step.

## 4 Methods

### 4.1 SNN models

All SNNs simulated in this paper have one hidden layer and an output layer. The hidden layer contains 100 LIF neurons for rate MNIST and Randman, and 256 LIF neurons for SHD. The output layer has one neuron unit per class of the corresponding benchmark problem. Our results compare feedforward and recurrent versions of two related SNN implementations; in all cases, the membrane time constant is *τ*_*m*_ = 10 ms and the firing threshold is *U*_*th*_ = 1 mV:

#### Standard SNNs

In Fig. 1 and the top row of Fig. 2B, we use a *standard SNN* in which the bias is unscaled and is applied from the first simulation time-step. The feedforward version of the standard SNN uses (1) for both layers, while the recurrent version employs (1) for the output layer and

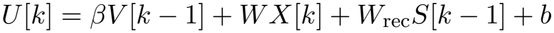

for the hidden layer, where

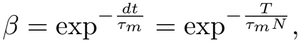

and where *V* [*k*] and *S*[*k*] are given by (1a) and (1c).

#### Modified standard SNNs

The remaining results in the paper employ the *modified standard SNN*, where the bias is scaled by (1 − *β*) and applied with a one-step delay; in the feedforward case, it is obtained by replacing (1b) by (1b^∗^) in the standard formulation. Taking into account recurrent weights in the hidden layer, and absorbing 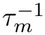 into the weight matrix, the full network takes the form

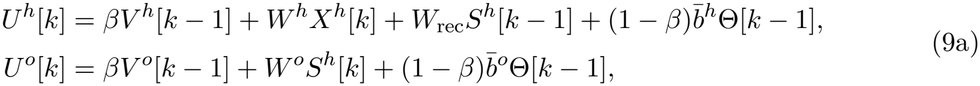

where

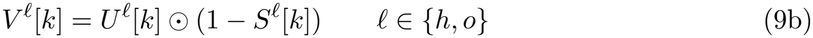

And

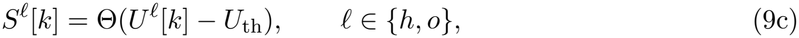

where Θ(·) denotes the Heaviside function, Θ[·] denotes the discrete-time unit step function such that Θ[*k*] = 0 for *k <* 0 and Θ[*k*] = 1 for *k* ≥ 0, and *U* ^*h*^[−1] = *U* ^*o*^[−1] = 0. Setting *W*_rec_ ≡ 0 recovers the feedforward architecture, while training *W*_rec_ recovers the recurrent architecture. The bottom row of Fig.2B and Figs. 3, 4, S4, S5 use the modified standard SNN (9).

#### Decision boundary

In all SNNs above, the class predicted by the model is the output neuron whose membrane potential before reset (summed over the trial) is the largest.

### 4.2 Datasets and input encoding

#### Rate MNIST

The MNIST dataset [35] contains 784 input channels with 10 output classes. Pixel intensities are normalised to [0, 1] to determine the rate of independent Bernoulli spike generators, with a maximum of 50Hz throughout. Each image is presented for a fixed physical duration *T* = 100 ms. Training uses a 45,000-image subset of the MNIST training set, while testing uses 2,048 images from the test set.

#### SHD

The Spiking Heidelberg Digits dataset [37] has 700 input channels and 20 output classes. Spike times are fixed and binned into steps of width *dt* over *T* = 1000 ms. If a channel spikes more than once per time-step, the input is taken as one collapsed spike in that bin. We use the official split of 8,156 training and 2,264 test samples.

#### Randman

The Randman dataset [36] has 20 input units and 10 output classes, a 1-dimensional manifold, *α* = 1 and 1000 samples per class. Each input spikes once, at a time between 0 and 50 ms, within a *T* = 100 ms trial. 80% of the samples are used for training and 20% for testing.

#### Re-sampled and padded inputs

To evaluate a network at a resolution *dt*^′^ other than its training *dt*, the input is modified in one of two ways. Re-sampled input draws the Poisson spike trains of rate MNIST again at the new *dt* = *dt*^′^, and re-bins SHD and Randman spike times at the new *dt* = *dt*^′^. Padded input keeps the spike times of the input generated at the original *dt*: for a finer *dt*^′^ = *dt/r* with integer *r*, a spike at step *k*_*s*_ is placed at step *rk*_*s*_ and every other step is zero.

### 4.3 Loss functions

No parameter regularisation is used in the paper. Output-layer membrane potentials are passed through the function

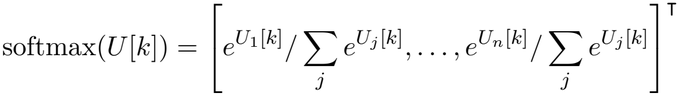

to produce class probabilities; two loss formulations are compared:

#### Per-step loss

All results except Fig. S5 are obtained by training SNNs with the per-step loss, where cross-entropy is evaluated at each time-step [40] and summed over the trial,

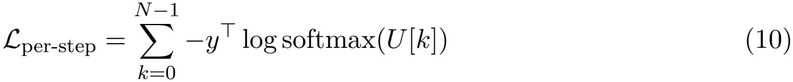

yielding an instantaneous classification error signal ℰ_*k*_ = softmax(*U* [*k*]) − *y* at each *k*, where *y* is the one-hot target vector. The loss trajectories plotted in Figs. 1 and 4 are corrected for the number of time-steps in (10) by dividing L_per-step_ by the number of time-steps *N* at the time of plotting. Appendix D shows that normalising the loss during training does not significantly affect our results.

#### Average loss

Appendix F investigates the average loss, a single cross-entropy on the time-averaged output membrane potential,

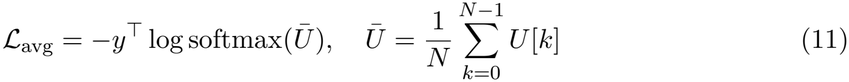

yielding a local error signal 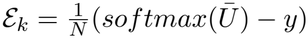 that is uniform across time-steps.

### 4.4 Surrogate gradient training

Training employs backpropagation through time (BPTT) and surrogate gradients (SG) [8].

#### Surrogate function

We employ a surrogate for the non-differentiable Heaviside function Θ(·) in (1c) or (9c) when it connects the hidden layer to the output layer (and in hidden-to-hidden connections in recurrent networks). In those cases, during the backward pass, the derivative of Θ(·) is replaced with the arctan surrogate according to [13]

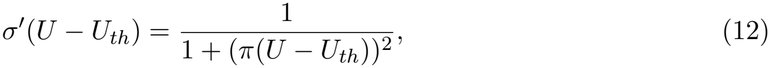

except in the recurrent Randman network, which uses SuperSpike [10], as in [36],

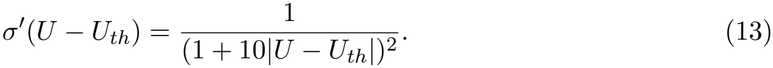

In addition, whenever Θ(·) in (1a) or (9b) implements a reset, its derivative is neglected. See Appendix G for exact surrogate gradient equations.

#### Gradient descent routine

Gradients are computed through the full N-step unrolled graph associated with the losses in Section 4.3, and weights updated with the Adam optimiser (*β*_1_ = 0.9, *β*_2_ = 0.999). Feedforward networks use a single learning rate for all parameters, while recurrent networks use a split learning rate. Mini-batches contain 128 samples, and each experimental condition is repeated across 5 random seeds controlling weight initialisation and Poisson input sampling. Test metrics are shared across all conditions for consistent comparison.

### 4.5 Gradient and Hessian measures

The gradients *g* = ∂*L/*∂*θ* in Fig. 4C-D and Fig. S5B were computed by BPTT with the same surrogate derivative as in training, over all parameters (input, recurrent and readout weights, and biases). We report its Euclidean norm ||*g*|| at the iteration it was calculated in, for each network and seed. They were evaluated every hundred iterations over training, at the point in parameter space reached at that iteration, from the loss each network was trained with: the per-step loss (10) for Fig. 4, and the average loss (11) for Fig. S5.

The curvature was evaluated at five evenly spaced iterations over training, excluding the first. We compute *H* as the derivative of gradient *g* with respect to the parameters. To approximate *H*, at each of the five iterations, we drew 20 random directions *v* from a standard normal distribution over the full parameter vector, normalised each to unit Euclidean norm, and computed the Hessian-vector product *Hv* = ∂(*g*^⊤^*v*)*/*∂*θ* through the gradient computation [53]. We then computed ||*Hv*||*/*||*g*|| at the same iteration [52], as this ratio is unchanged when the loss is multiplied by a constant, and took the geometric mean across all directions. Computations used 32-bit precision and were repeated in 64-bit precision when a value overflowed.

### 4.6 Parameters per figure

**Table 1:**
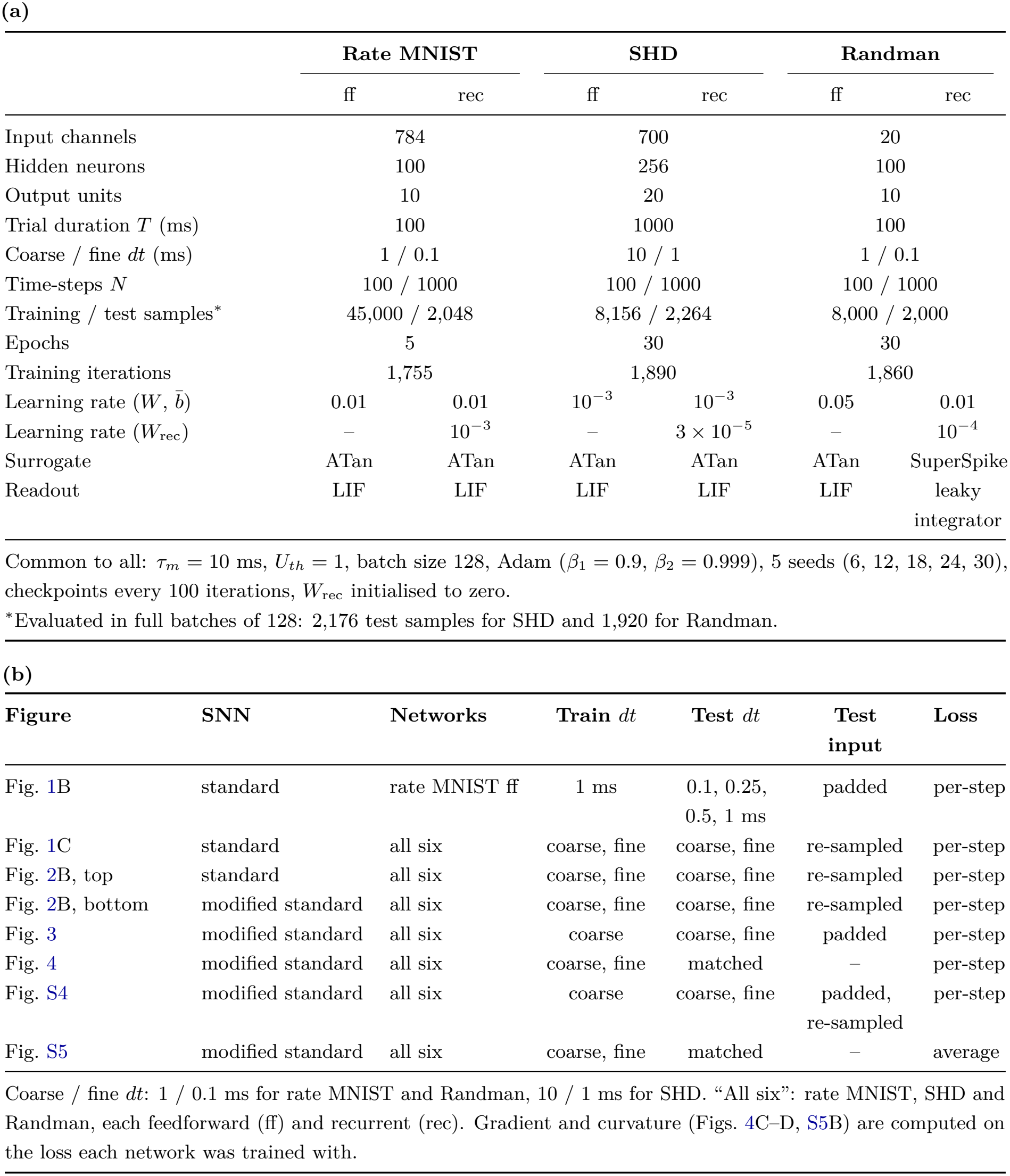
Simulation parameters. **(a)** Network and training parameters, shared by every figure in which a network appears. **(b)** Conditions used in each figure.

| **(a)** |  |  |  |  |  |  |
|  | **Rate MNIST** |  | **SHD** |  | **Randman** |  |
|  | ff | rec | ff | rec | ff | rec |
|---|---|---|---|---|---|---|
| Input channels | 784 |  | 700 |  | 20 |  |
| Hidden neurons | 100 |  | 256 |  | 100 |  |
| Output units | 10 |  | 20 |  | 10 |  |
| Trial duration *T* (ms) | 100 |  | 1000 |  | 100 |  |
| Coarse / fine *dt* (ms) | 1 / 0.1 |  | 10 / 1 |  | 1 / 0.1 |  |
| Time-steps *N* | 100 / 1000 |  | 100 / 1000 |  | 100 / 1000 |  |
| Training / test samples<sup>*</sup> | 45,000 / 2,048 |  | 8,156 / 2,264 |  | 8,000 / 2,000 |  |
| Epochs | 5 |  | 30 |  | 30 |  |
| Training iterations | 1,755 |  | 1,890 |  | 1,860 |  |
| Learning rate (*W*, *b̄*) | 0.01 | 0.01 | 10<sup>−3</sup> | 10<sup>−3</sup> | 0.05 | 0.01 |
| Learning rate (*W*<sub>rec</sub>) | – | 10<sup>−3</sup> | – | 3 × 10<sup>−5</sup> | – | 10<sup>−4</sup> |
| Surrogate | ATan | ATan | ATan | ATan | ATan | SuperSpike |
| Readout | LIF | LIF | LIF | LIF | LIF | leaky integrator |
| **(b)** |  |  |  |  |  |  |
| **Figure** | **SNN** | **Networks** | **Train** *dt* | **Test** *dt* | **Test input** | **Loss** |
| Fig. 1B | standard | rate MNIST ff | 1 ms | 0.1, 0.25, 0.5, 1 ms | padded | per-step |
| Fig. 1C | standard | all six | coarse, fine | coarse, fine | re-sampled | per-step |
| Fig. 2B, top | standard | all six | coarse, fine | coarse, fine | re-sampled | per-step |
| Fig. 2B, bottom | modified standard | all six | coarse, fine | coarse, fine | re-sampled | per-step |
| Fig. 3 | modified standard | all six | coarse | coarse, fine | padded | per-step |
| Fig. 4 | modified standard | all six | coarse, fine | matched | – | per-step |
| Fig. S4 | modified standard | all six | coarse | coarse, fine | padded, re-sampled | per-step |
| Fig. S5 | modified standard | all six | coarse, fine | matched | – | average |

Common to all: *τ*<sub>*m*</sub> = 10 ms, *U*<sub>*th*</sub> = 1, batch size 128, Adam (*β*<sub>1</sub> = 0.9, *β*<sub>2</sub> = 0.999), 5 seeds (6, 12, 18, 24, 30), checkpoints every 100 iterations, *W*<sub>rec</sub> initialised to zero.
<sup>\*</sup>Evaluated in full batches of 128: 2,176 test samples for SHD and 1,920 for Randman.
Coarse / fine *dt*: 1 / 0.1 ms for rate MNIST and Randman, 10 / 1 ms for SHD. “All six”: rate MNIST, SHD and Randman, each feedforward (ff) and recurrent (rec). Gradient and curvature (Figs. 4C–D, S5B) are computed on the loss each network was trained with.

### 4.7 Implementation details

All simulations were implemented in PyTorch [46] and run on MPS and CUDA. All weights and biases are initialised from PyTorch’s default nn.Linear initialisation 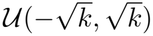 with *k* = 1*/n*_in_ [46], where *n*_in_ is the fan-in of each layer. Throughout, whenever it is used, the recurrent weight matrix *W*_rec_ is fully connected (self-connections are not masked) and initialised to zero, so that recurrent networks begin training as effectively feedforward ones, and acquire recurrent structure from the learning dynamics alone. In the recurrent Randman network, defined with a non-spiking readout, we fix *S*^*o*^[*k*] ≡ 0 for all *k* ≥ 0 in (9); this corresponds to a non-spiking leaky integrator, and is the configuration in which the network trains (the Sum readout used in [36]).

The LIF neuron implementation (with a hard-reset modification), network forward pass, and training-loop scaffold were adapted from snnTorch [5]. Spike encoding, multi-resolution training and evaluation protocols, checkpointing, and all experimental conditions are our own.

## Data availability

The code used to train and evaluate all networks and to generate the figures in this study is openly available at https://github.com/olearylab/SNNdiscretization.

## Acknowledgements

P.P. is supported by the Cambridge Trust, the Trinity Henry Barlow and the Trinity Hall Brockhouse scholarships. T.B.B. is supported by the Royal Society and acknowledges the support of the Kavli Foundation during the early stages of this work.

## AI disclosure statement

The authors used Claude to assist with writing some of the code for the simulations and language editing. All scientific content, experiments, analyses and derivations are the authors’ own. The authors reviewed and verified all AI-assisted output and take full responsibility for the content of this article.

## Appendix

### A Discretisation choices in the literature

Tables S1-S3 summarise how the time-step is set, and what firing rates result, in well-cited SNN studies.

Table S1 covers studies in which the time-step is an index with no physical duration; Table S2 covers event-based data, where the time-step is a physical bin width; Table S3 covers input and hidden firing rates. Entries are selected to show that each regime occurs in established work, not that it is typical.

**Table S1:** Time-step as an index. In these studies the time-step has no physical duration in the neuron model, so whether *dt* resolves the relevant timescale cannot be evaluated even in principle. This is defensible for static-image classification, but these networks never interface with physical time and specify no *dt*. Deploying one on hardware, or on any system running in real time, requires choosing a *dt*, and our results show that choice is not neutral.

| **Study** | **No. of time-steps** | **Physical duration** |
|---|---|---|
| Deng et al. [40] | *N* = 2–10 | none; leak factor 0.5, dimensionless |
| Fang et al. [71] | *N* = 4 (ImageNet); *N* = 16 (DVS Gesture) | none |
| Fang et al. [13] | *N* = 8–20; learnable *τ* in time-step units (*τ* > 1) | none |
| Wu et al. [39] | *N* = 4–8; analog input via learnable encoding layer | none in the neuron model (*dt*/*τ* absorbed into decay factor and weights); input binned at 5 ms on N-MNIST and DVS-CIFAR10 |
| Kim and Panda [41] | *N* = 25–50 | none; leak factor *λ* < 1, dimension-less |
| Rathi and Roy [42] | *N* = 5 (ImageNet, CIFAR-100); 5–10 (CIFAR-10) | none; one time-step is one forward pass |
| Zhou et al. [15] | *N* = 4 (static), 10–16 (DVS) | none; *N* merged with the batch di-mension |
| Fang et al. [43] | *N* set by the user, no default | none; the LIF update has no *dt* and *τ* is in units of time-steps |

**Table S2:** Time-step on event-based data. On SHD alone, published *dt* values span 0.5–10 ms. To our knowledge, none of these studies report evaluating a trained network at a temporal resolution other than the one used for training. Section 2.1 shows that networks trained at one of these resolutions do not necessarily transfer to another.

| **Study** | **Dataset** | *dt* | **Input han-dling** | **Hidden/output rate** |
|---|---|---|---|---|
| Cramer et al. [37] | SHD, SSC | 0.5 ms, *T* = 1.0 s | 700 chan-nels | penalised above 100 spikes/trial |
| Bittar and Garner [72] | SHD, SSC | 1 ms (model step) | 700 chan-nels × 100 time-steps | ∼10 Hz mean |
| Zenke and Vogels [36] | SHD | 2 ms, 500 steps | native events | up to 500 Hz, un-regularised |
| Baronig et al. [24] | SHD, SSC | 4 ms | 700 → 140, integer counts | not re-ported |
| Hammouamri, Khalfaoui-Hassani, and Masquelier [73] | SHD, SSC | 10 ms | 700 → 140, zero-padded | not re-ported |
| Wang et al. [74] | SHD, SSC | 1, 4, 10 ms (swept) | 700 → 140 | not re-ported |

**Table S3:** Firing rates. At 1000 Hz with *dt* = 1 ms, *λdt* = 1: the per-bin spike probability saturates and the encoding is no longer stochastic. Diehl et al. [75] note this explicitly as an advantage, since bright pixels then fire at every time-step and inputs cannot be partly presented.

| **Study** | **Training** | **Dataset** | **Input rate** | **Hidden/ output rate** | *dt* |
|---|---|---|---|---|---|
| Diehl et al. [75] | ANN→SNN | MNIST | up to 1000 Hz Poisson (best of 25–1000 Hz sweep) | not re-ported | 1 ms, 500 steps |
| Bellec et al. [11] | SG (LSNN) | L2L regression, meta-RL | *r<sub>max</sub>* = 200Hz (L2L) or *r<sub>max</sub>* = 500Hz (meta-RL) | 10–20 Hz, regularised | 1 ms |
| Zenke and Vogels [36] | SG | SHD | not re-ported | up to 500 Hz, un-regularised | 2 ms |
| Cramer et al. [37] | SG | SHD, SSC | not re-ported | penalised above 100 spikes /trial | 0.5 ms |

### B Alternative discretisations of the LIF neuron

As mentioned in Section 2.2.2, two discretisation schemes which can be used to define SNNs are *impulse-invariant* and *step-invariant* discretisation. We re-derive those schemes below for completeness. To do so, we consider the continuous-time system

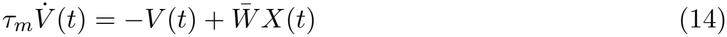

where *τ*_*m*_ is a positive constant, 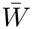 is a constant weight matrix, and *X*(*t*) is an arbitrary input to be defined. Different discretisation schemes lead to different ways of rescaling the weights when changing temporal resolutions. Section B.4 illustrates these rescalings in a single neuron.

#### B.1 Impulse-invariant discretisation

Impulse-invariant discretisation (IID) matches the impulse response of the system

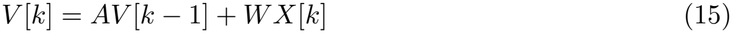

at discrete-time index *k* with the impulse response of (14) at continuous time *t* = *kdt*. The continuous-time input-to-state impulse response matrix of (14) is given by

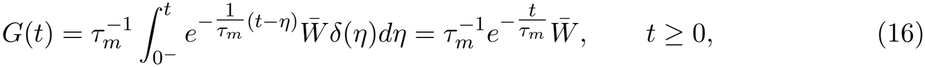

where the *j*^th^ column of *G*(*t*) is the impulse response from the input channel *X*_*j*_ to the state *V*. The discrete-time impulse response matrix of (15) is given by

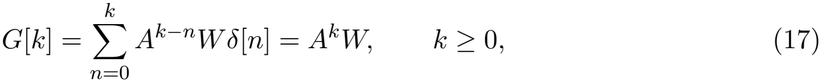

where we recall that a discrete-time impulse is defined by *δ*[0] = 1 and *δ*[*k*] = 0 otherwise.

The IID scheme is obtained by equating *G*[*k*] = *G*(*kdt*) in (16) and (17). Hence it follows that

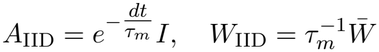

correspond to the *A* and *W* matrices of the system (15) when it is obtained with IID.

Notice that the weight matrix *W*_IID_ does not depend on *dt*. Hence, when re-sampling a system obtained with IID, we are not required to rescale the weight matrix. This is the synaptic part of the neuron model used throughout the paper, see Eqs. (1), (3), and (1b^∗^). Spikes are impulses, so IID is the scheme that is exact for spiking input.

#### B.2 Step-invariant discretisation (Zero-Order Hold)

Step-invariant discretisation (SID) matches the step response of the system

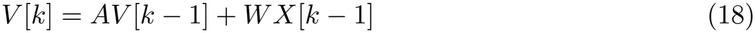

at discrete-time index *k* with the step response of (14) at continuous time *t* = *kdt*. The resulting scheme is equivalent to the so-called Zero-Order Hold (ZOH) scheme [31, 32]. The continuous-time input-to-state step response matrix of (14) is given by

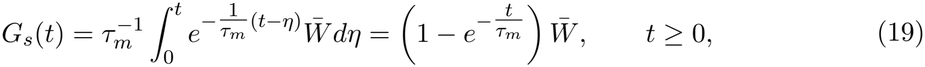

where the *j*^th^ column of *G*_*s*_(*t*) is the step response from the input channel *X*_*j*_ to the state *V*. The discrete-time step response matrix of (18) is given by

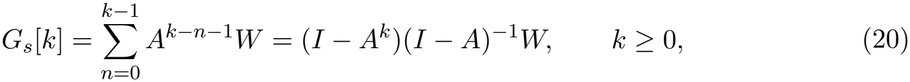

where it is assumed that *I* − *A* is invertible.

The SID scheme is obtained by equating *G*_*s*_[*k*] = *G*_*s*_(*kdt*) in the step responses (19) and (20). Hence it follows that

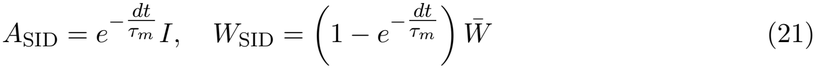

correspond to the *A* and *W* matrices of the system (18) when it is obtained with SID.

Notice that the weight matrix *W*_SID_ depends on *dt*. Hence, when re-sampling a system obtained with SID, we must rescale the *W* matrix appropriately:

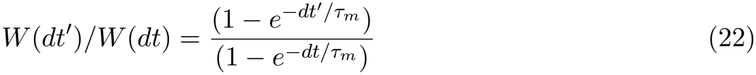

so that the re-sampled system responds to a *step* input similarly to the original one.

The bias is a constant input, so SID is the scheme that it is exact for. Applying it gives 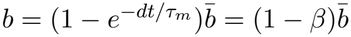, the scaled bias of Section 2.2.3, which must also be applied with a one-step delay. The standard formulation instead adds an unscaled *b* from the first step.

#### B.3 Forward-Euler discretisation

The forward-Euler discretisation (FED) scheme is obtained by replacing the derivative in the continuous-time system (14) by means of a simple finite-difference approximation (*V* [*k* + 1] − *V* [*k*])*/dt*, giving:

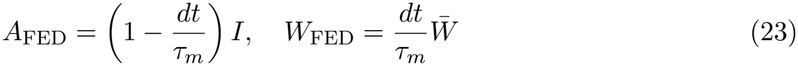

Notice that the FED scheme is equivalently obtained from a first-order approximation of the SID scheme (5). As in that case, re-sampling a system obtained with the FED requires scaling the *W* matrix appropriately in order to obtain similar system responses, here by *dt*^*′*^*/dt*. Unlike SID, in general neither the step nor the impulse responses of re-sampled systems will exactly match that of the original system.

#### B.4 Single-neuron illustration

Fig. S1 shows a single LIF neuron driven by either spike or step input, presented at a coarse *dt* (1ms), and padded to a fine *dt* (0.1ms), under each scheme.

Under IID, the membrane at the coarse time-steps and the output spike times are identical at both resolutions, with no weight rescaling.

Under SID and FED, the unrescaled network at the fine *dt* receives inputs about ten times stronger. With the rescaling above, both recover the coarse response.

Transfer across resolutions therefore depends on matching the weight scaling to the discretisation scheme. The scaling that works for one scheme will not hold for another.

**Figure S1:**
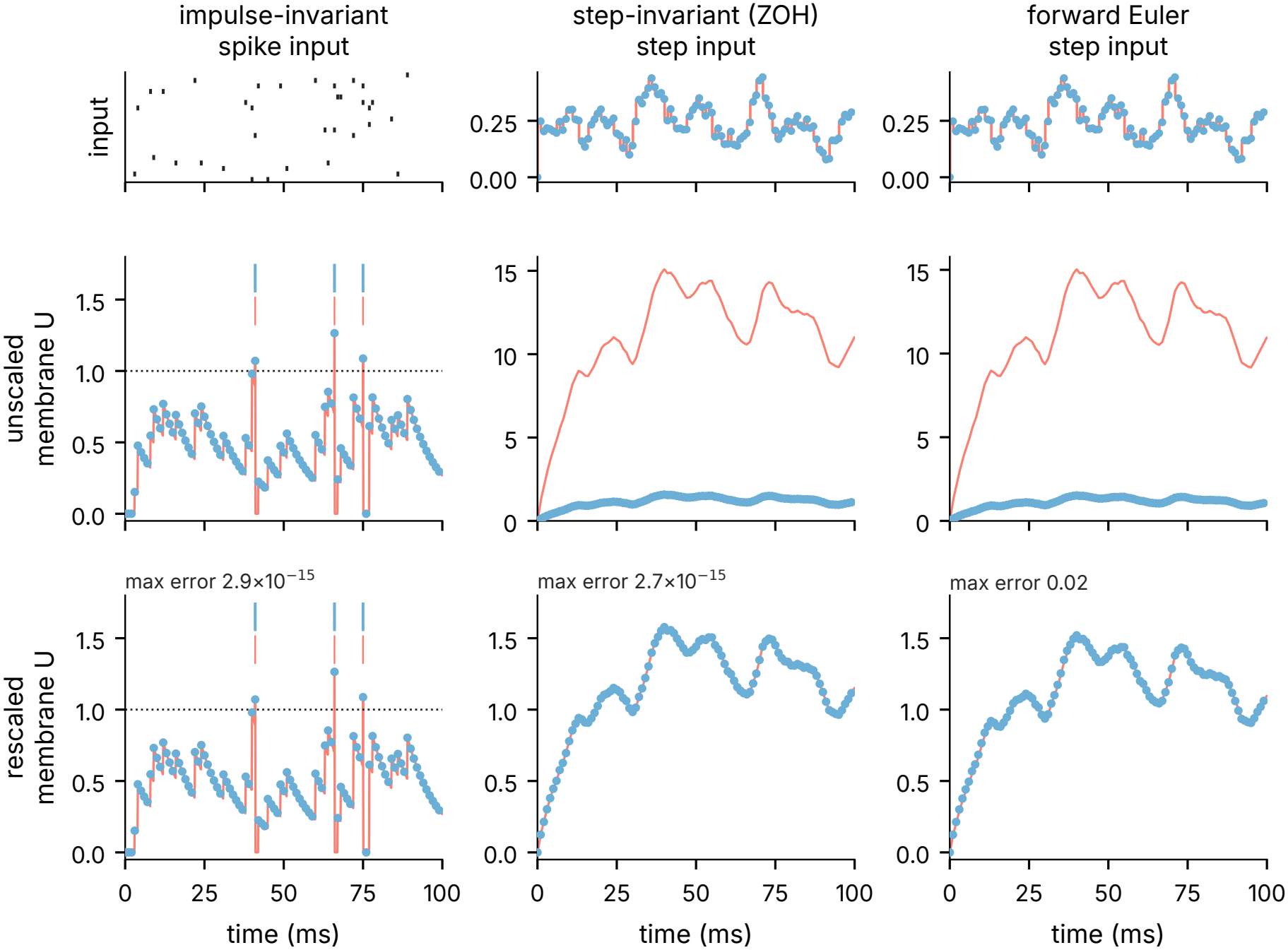
Impulse- and step-invariant discretisation schemes are exact for the appropriate type of input. A single LIF neuron (*τ*_*m*_ = 10 ms) is simulated at *dt* = 1 ms (blue) and *dt* = 0.1 ms (red). The impulse-invariant neuron (left) receives 20 Poisson spike trains at 20 Hz, zero-padded onto the fine grid, with threshold *U*_*th*_ = 1*mV*. The step-invariant (middle) and forward-Euler (right) neurons receive an input held constant within each coarse step and are shown without threshold, so that the panels reflect the discretisation alone. Top: input. Middle: membrane potential with the weights unchanged. Bottom: membrane potential with the weights rescaled by each scheme’s factor. The coarse-*dt* membrane is shown only at the time-steps where it is defined.

### C Effect of bias delay

Section 2.2.3 shows that the scaled bias must be applied with a one-step delay (*q* = 1 in (3)) for sub-threshold dynamics to be *dt*-invariant. Fig. S2 shows what happens when the delay is omitted. We repeat the comparison of Fig. 3, in which a network trained at the coarse time-step is run at the coarse and fine time-steps on identical padded input, but here we also vary whether the bias is applied from the second time-step (*q* = 1) or the first (*q* = 0). All other parameters are the same in both cases.

With the delay, the hidden membranes of feedforward networks agree at the two time-steps to within float64 rounding for the whole trial. Recurrent networks agree to the same precision until the first hidden spike and diverge immediately after it, when recurrent input first arrives (Section 2.3).

Without the delay, the membranes at the two time-steps already differ before any hidden neuron has spiked, in both architectures. In feedforward networks this difference then decays over the trial. This is because with *q* = 0, the bias-driven membrane runs one step ahead of the continuous solution (Section 2.2.3), so at time *t* the membrane at the coarse and fine time-step differ by

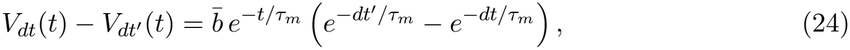

which vanishes in the steady state. This error is still far above rounding error at the end of the 50ms shown for rate MNIST and Randman, and reaches rounding error only after about 300ms in SHD. In recurrent networks the difference before the first spike is the same, and after the first spike it is indistinguishable from the divergence seen with bias delay. The delay is therefore what makes the sub-threshold dynamics exactly *dt*-invariant, and what allows the remaining divergence in recurrent networks to be attributed to the grid-constrained spiking.

**Figure S2:**
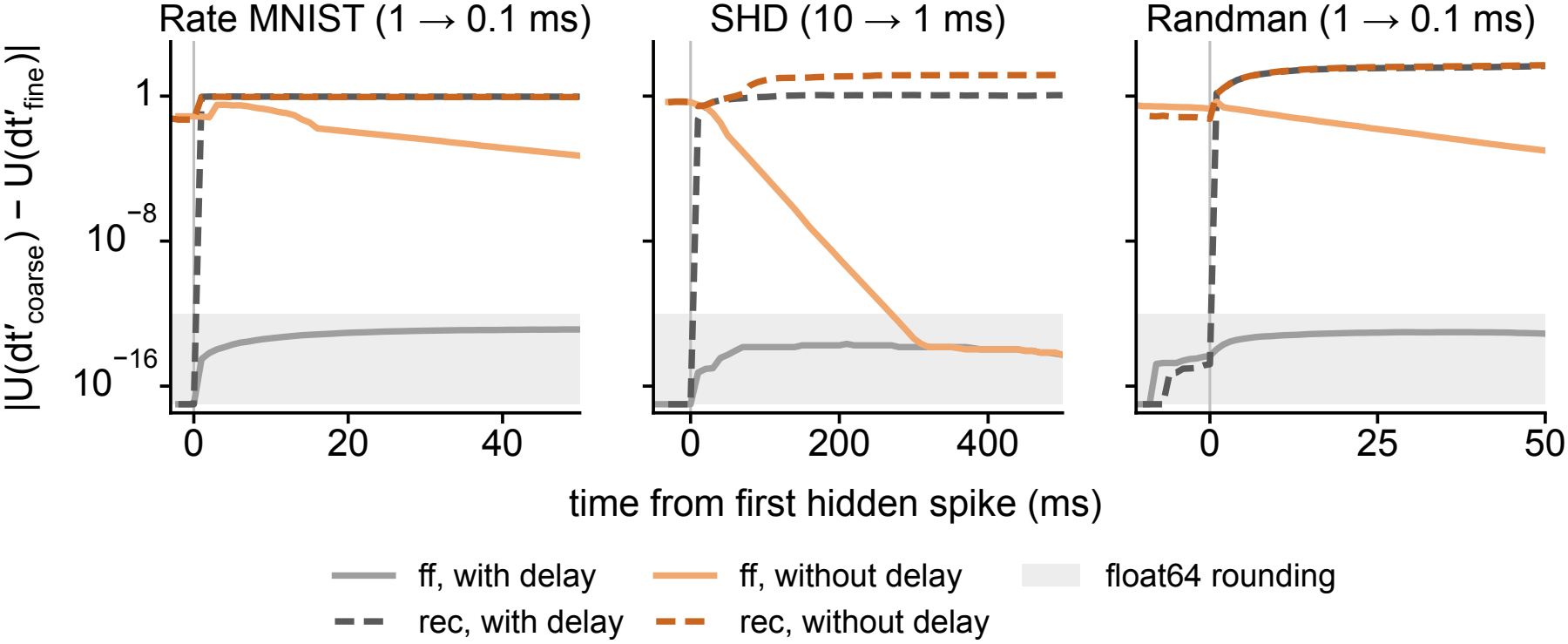
Without one-step delay in the bias, sub-threshold *dt*-invariance collapses. Absolute difference between the hidden membrane potentials before reset at the coarse and fine time-steps, against time from the first hidden spike, for networks trained at the coarse time-step and evaluated on both the coarse input and padded fine input, as in Fig 3. The bias is applied with a one-step delay (grey) or from the first time-step (orange). Lines show the median over test samples of the maximum over hidden neurons with 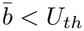, for feedforward (solid) and recurrent (dashed) networks, computed in float64. The grey band is the float64 rounding error.

### D Scaling the per-step loss during training

All networks in this paper were trained with the per-step loss (10), which sums the cross-entropy over the *N* = *T/dt* time-steps of a trial; the losses and gradient norms shown in Figs. 1 and 4 are divided by *N* only at the time of plotting. For a given network and time-step, *N* is fixed, so training on the sum or on the mean changes the loss only by a constant factor, and with Adam the parameter updates are expected to be approximately unchanged (Section 4.4). To check this, we retrained the recurrent rate MNIST network, which learns the task at both time-steps, with the per-step loss multiplied by *dt/*1 ms. This leaves the loss at the coarse time-step unchanged and divides the loss at the fine time-step by ten, so that at both time-steps the training objective is proportional to the mean loss per time-step.

The loss per time-step over training was nearly identical for the two objectives at both time-steps, and in both cases it remained higher at the fine time-step than at the coarse one (Fig. S3A). Matched and cross-*dt* accuracies were the same under the two objectives to within the variation across seeds, for both padded and re-sampled input (Fig. S3B). Scaling the loss during training therefore neither removes the effect of the time-step on training nor changes how the trained networks transfer.

**Figure S3:**
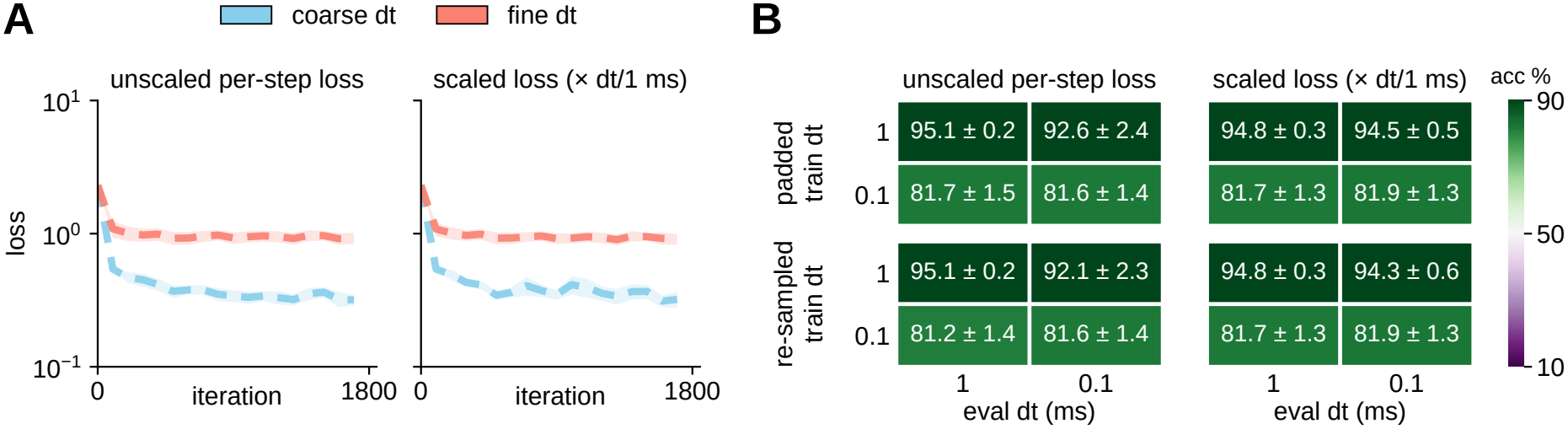
Scaling the per-step loss during training does not change the results. Recurrent modified standard SNNs trained on rate MNIST at the coarse (blue, 1 ms) or fine (red, 0.1 ms) time-step, with the summed per-step loss (10) as in the main text (left of each pair) or with the per-step loss multiplied by *dt/*1 ms (right of each pair). **(A)** Test loss per time-step (loss divided by *N*) over training. Shading shows the standard deviation over seeds. **(B)** Test accuracy for networks trained at each time-step (rows) and evaluated at each time-step (columns), with padded input (top) and re-sampled input (bottom). Values are mean ± SEM over seeds. The networks trained with the scaled loss were trained separately from those in the main text.

### E Firing rates and inter-spike intervals

Section 2.3 shows that spikes at the fine resolution cannot be aligned to the coarse one. Here we ask how the amount of hidden activity changes. We compare hidden-layer firing rates at the coarse and fine time-steps, with the input either padded or re-sampled (re-encoded at the fine resolution), as it would be in standard deployment (Fig. S4A).

In feedforward networks, hidden rates are essentially unchanged under padded input and increase only when the input itself is re-encoded, so this change is inherited from the input. In recurrent networks, hidden rates increase substantially under both input conditions, generated by the network itself.

The distributions of the inter-spike intervals (ISIs) show how this happens (Fig. S4B). At the coarse resolution, two spikes from the same neuron cannot be closer than one coarse time-step. At the fine time-step, most recurrent hidden layer ISIs are shorter than this. In feedforward networks, intervals shorter than a coarse time-step appear only when the input is re-sampled. Hence, two networks that classify equally well may do so with a different number of spikes.

**Figure S4:**
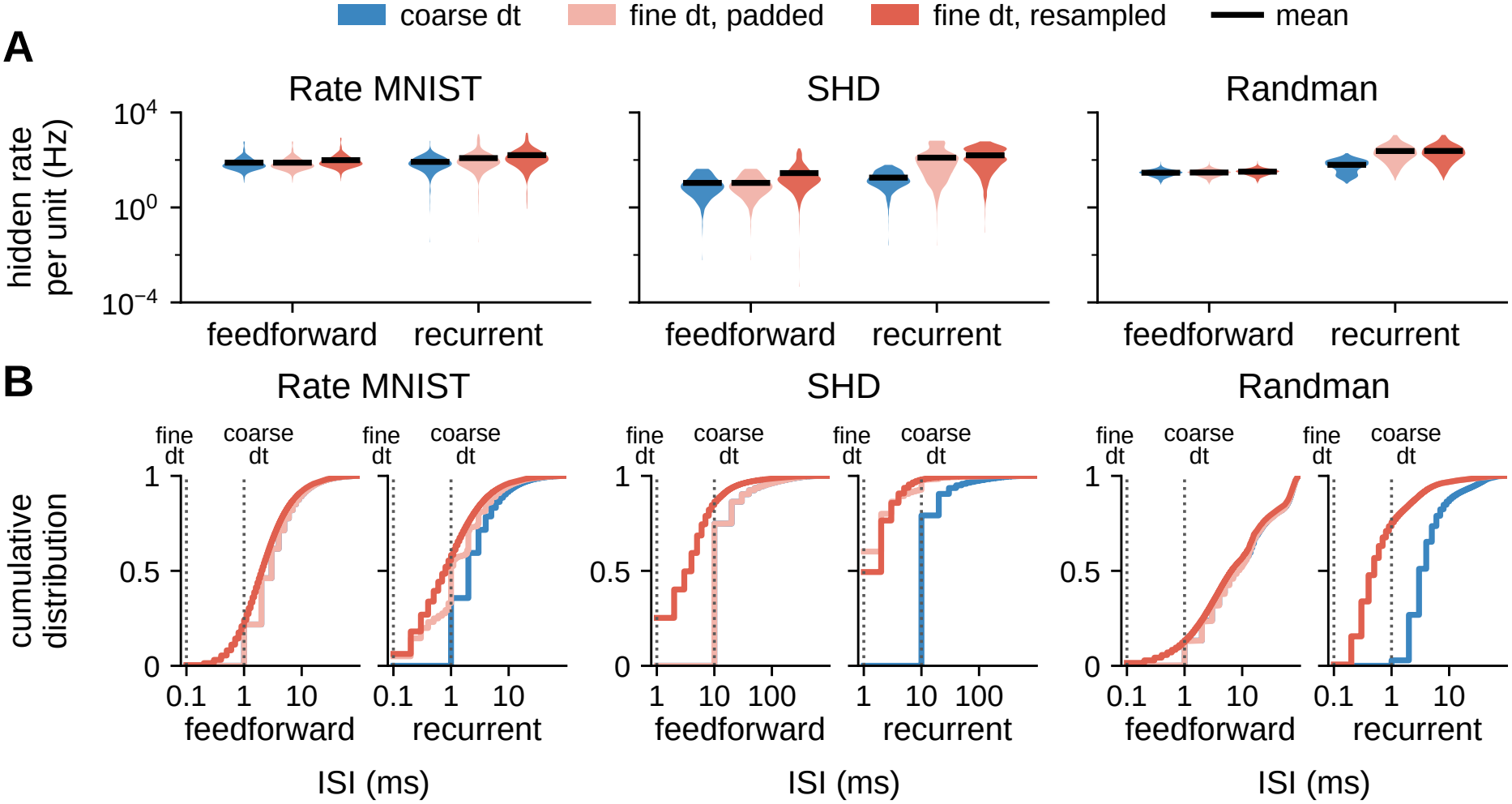
Firing rates and ISIs at coarse and fine time-steps. Feedforward and recurrent modified standard SNNs, Equation (9) in Methods, are trained at the coarse time-step, and are evaluated at the coarse time-step (blue), at the fine time-step with input padded onto the finer grid (light red), and at the fine time-step with input re-encoded at the fine time-step (red). **(A)** Hidden layer firing rate per unit (Hz), averaged over test samples. Violins show the distribution over units, pooled across seeds; black lines mark the mean over all units. **(B)** Cumulative distribution of hidden-layer ISIs for feedforward (left) and recurrent (right) networks, pooled over units, test samples and seeds. Dotted vertical lines mark the fine and coarse time-steps.

### F Average loss

All networks in the main text were trained with the per-step loss (10), which is the cross-entropy of the output membrane potential, summed over all *N* = *T/dt* steps. To check how the choice of the cost function affects *dt*-dependence, we also trained every network with a single cross-entropy on the time-averaged output membrane potential (11). This objective has a single term per trial and does not demand the correct classification at every instant. All other settings were as in Fig. 4.

The average loss did not remove the difficulty of training recurrent networks at the fine time-step (Fig. S5A). Like with per-step loss, recurrent networks trained at the fine time-step reached a lower test accuracy than those trained at the coarse time-step on all three datasets, while feedforward networks reached comparable accuracies at both time-steps. The curvature relative to the gradient was also larger at the fine time-step under both objectives, in every dataset and architecture (Fig. S5B). In SHD, the extent of this increase depended on the choice of loss: in recurrent networks, this ratio was many orders of magnitude smaller with the average loss than with the per-step loss, yet the accuracy at the fine time-step remained well below that at the coarse time-step. The effect of the time-step on training is therefore not specific to the per-step loss.

**Figure S5:**
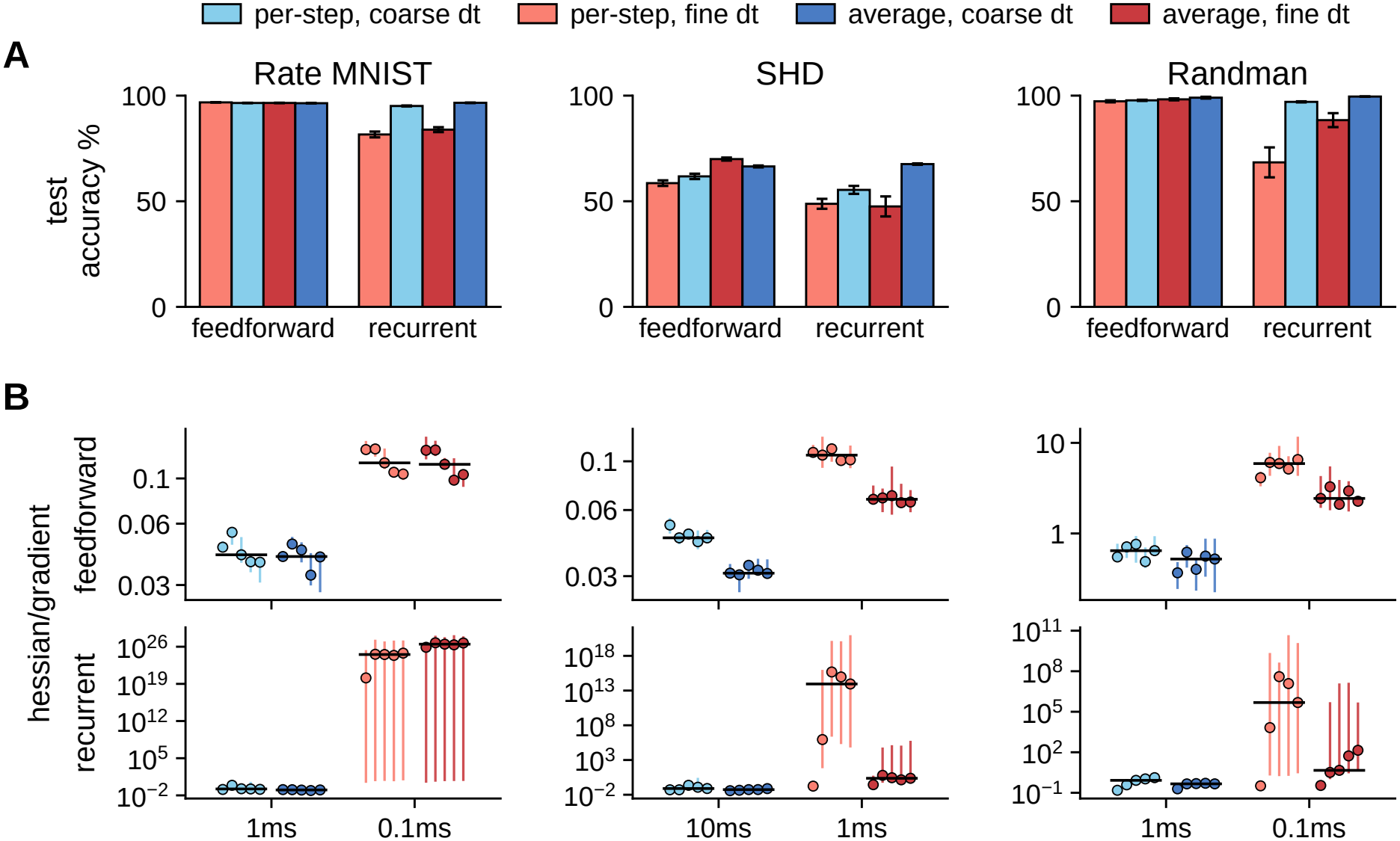
The choice of objective does not remove the effect of time-step on training. Modified standard SNNs (9), trained and evaluated at the same time-step, coarse (blue; 1 ms, or 10 ms for SHD) or fine (red; 0.1 ms, or 1 ms for SHD), with the per-step loss (light) or the average loss (dark). **(A)** Test accuracy at the end of training, mean ± SEM over seeds. **(B)** Curvature ∥*Hv*∥ (where *H* is the Hessian) divided by the gradient norm ∥*∂L/∂θ*∥, at five points over training, on a logarithmic scale. Each dot is one point: the median over seeds of the geometric mean over 20 random unit directions *v* in parameter space. Whiskers show the range over seeds and the black bar the median over points recorded over training. Top: feedforward; bottom: recurrent.

### G SNN gradient derivation

In this section, we derive the exact equations of the forward pass, backward pass and parameter surrogate gradients for the modified standard SNN (9) and the per-step loss (10); we then analyse the effect of varying *dt* in the resulting gradients.

In Section G.1 we recall the backpropagation equations for a general discrete-time non-linear system, equating the backward pass with the so-called adjoint or costate dynamics [76]. In Section G.2, we apply those equations to the two-layer SNN model, recovering exact expressions for the surrogate gradients of the per-step loss.

The remaining sections demonstrate that exploding gradients and ill-conditioned loss landscapes may occur in two different scenarios.

Section G.3 shows that gradients of hidden layer weights may ‘explode’ due to large transients in the costate dynamics, which is otherwise well-behaved in the input-to-state stability sense. Section G.4 shows that, in addition, in the recurrent case, exploding gradients may occur due to a more fundamental destabilisation of the adjoint dynamics.

#### G.1 Gradients of a general nonlinear system

Consider a general discrete-time dynamical system

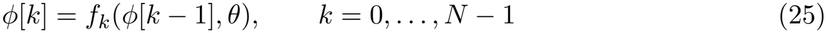

with total loss

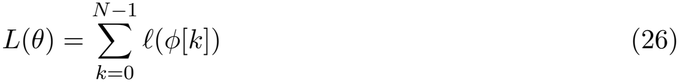

where *l*(·) is scalar-valued and differentiable.

Backpropagation can easily be derived by solving the constrained optimisation problem

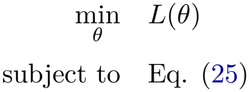

using Lagrange multipliers, see e.g. [76]. The gradient of the loss with respect to the parameters is given by

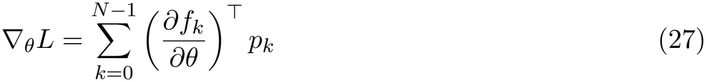

where *p*_*k*_, called the *adjoints* or *costates*, are computed by means of the recursion

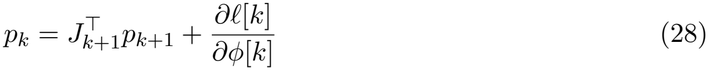

with the state Jacobian matrix given by

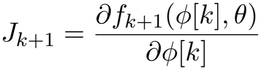

and terminal condition given by

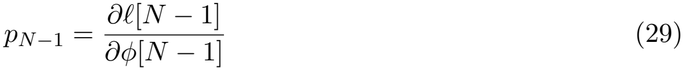

Hence the gradients are obtained in two steps: first, one solves for the trajectory *ϕ*[*k*] using the *forward pass* (25); second, one recovers the gradient from (27) by solving the *backward pass* (28).

#### G.2 Gradients of the modified standard SNN

We apply the preceding backpropagation equations to the modified standard SNN (9), using superscripts *h* and *o* to distinguish the hidden and output layers. For each layer, *U* ^*l*^[*k*] and *S*^*l*^[*k*], *l* ∈ {*h, o*}, denote the membrane potential before reset and the spike indicator vector, respectively. The external input is *X*^*h*^[*k*], while the output-layer input is *X*^*o*^[*k*] = *S*^*h*^[*k*]. Let *n*_*x*_, *n*_*h*_, and *n*_*o*_ denote the input, hidden, and output dimensions. The weight matrices are

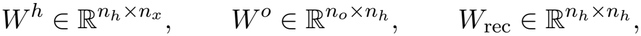

where *W* ^*h*^ maps external inputs to hidden neurons, *W* ^*o*^ maps hidden spikes to output neurons, and *W*_rec_ describes recurrent connections within the hidden layer. Setting *W*_rec_ = 0 gives the feedforward architecture.

##### Jacobians

We define

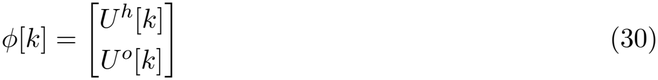

as the full state vector of the SNN. To obtain a nonlinear system in the precise form (25), it suffices to substitute (9b) and (9c) into (9a). Let

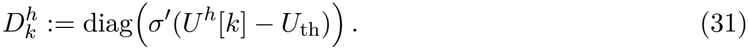

denote the surrogate Jacobian of *S*^*h*^[*k*], with respect to *U* ^*h*^[*k*]. Then, with our state *ϕ*[*k*] defined as (30) and the update map *f*_*k*+1_(*ϕ*[*k*], *θ*) given by the right-hand side of (9a) after substitution of (9b) and (9c), we obtain the full state surrogate Jacobian

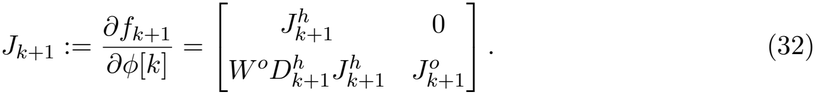

where the matrices

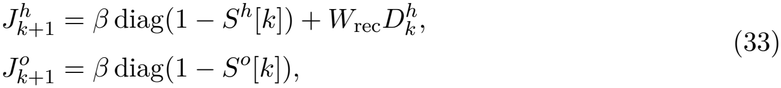

are computed while neglecting the gradients of the terms implementing the membrane reset.

Notice that 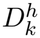 and 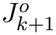 are diagonal, whereas 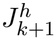 need not be diagonal when *W*_rec_ ≠ 0. The instantaneous per-step loss (Section 4.3) is given by

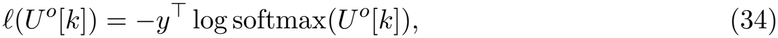

so that

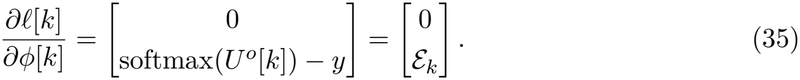

##### Adjoint (costate) dynamics

Writing the costate of the stacked state as

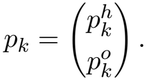

and substituting (32) and (35) into (28), we obtain the backward surrogate gradient recursion

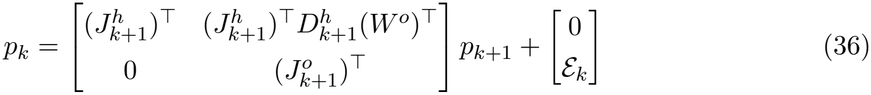

for *k* = *N* − 2, …, 0, with terminal conditions

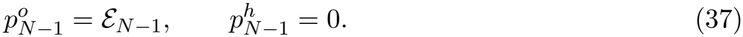

Notice that the hidden terminal costate is zero since the instantaneous loss depends only on the output voltages.

##### Weight matrix gradients

To compute the gradients of the per-step loss with respect to the SNN weights, we apply (27) with *ϕ*[*k*] given by (30), *f*_*k*_ given by the right-hand side of (9a) after substitution of (9b) and (9c), and *θ* = vec(*W* ^*h*^) or *θ* = vec(*W* ^*o*^). Hence, for the hidden layer weights, we have

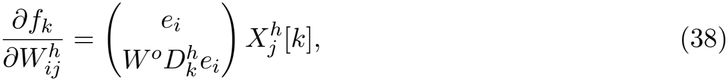

Where 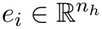 is the *i*th coordinate vector. Hence

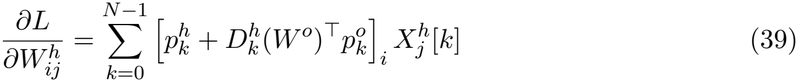

Where 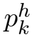 and 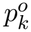 are the costates obtained from (36). Equivalently, we have

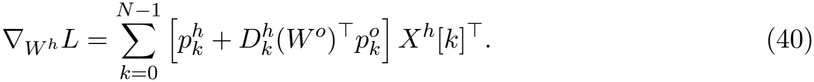

where 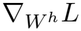denotes the matrix whose entry (*i, j*) is given by the scalar 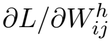. The output layer gradients and the recurrent connection weights can be recovered in a similar fashion as

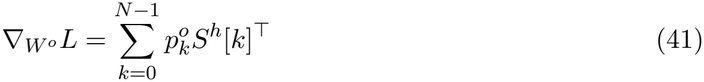

And

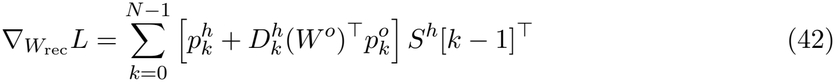

respectively.

Notice that (40)-(42) can be interpreted as pure discrete-time integrators of a costate-dependent signal. Furthermore, since *X*^*h*^[*k*], *S*^*h*^[*k*] and *S*^*h*^[*k* − 1] all belong to {0, 1}, whether the size of the gradients ‘explode’ for large *N* is largely a question of whether the costates *p*_*k*_ grow large—even if transiently—in the positive or the negative direction.

Hence the conditioning of the cost landscape can be studied from the perspective of the stability of the costate dynamics (36), and the resulting behaviour of the costates. This is the subject of the following two sections.

#### G.3 Effect of *dt* on the gradients: the feedforward case

We first consider the transient behaviour of the costates of the feedforward architecture, when *W*_rec_ ≡ 0. For that purpose let us define the matrix

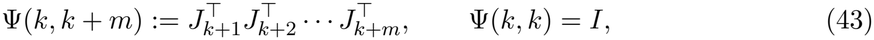

where *J*_*k*_ is given by (32). For 0 ≤ *k < k* + *m* ≤ *N* − 1, unrolling the costate recursion (36) yields

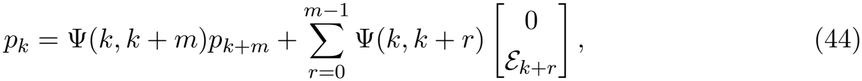

which reveals the role of Ψ(*k, k* + *m*) as a state transition matrix. It can easily be shown from (44) that if ∥Ψ(*k, k* + *m*)∥_2_ → 0 exponentially fast as *m* increases, uniformly in *k* ≥ 0, then the costate dynamics are input-to-state stable [32]: the costates remain bounded for every bounded input sequence E_*k*_ and bounded terminal condition.

We investigate the behaviour of Ψ(*k, k* + *m*) and its consequence for the costates. To begin, we substitute (32) in (43) to obtain

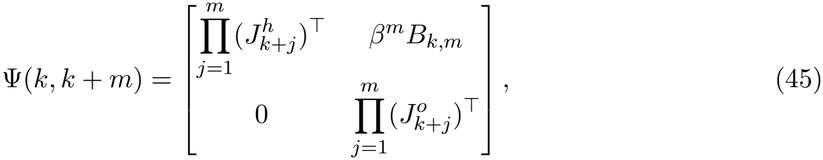

Where 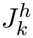 and 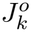 are given by (33), *B*_*k,m*_ is given by

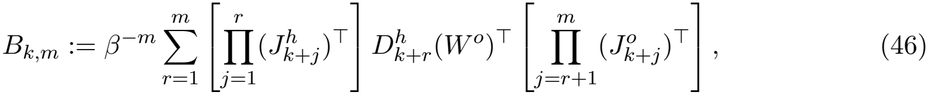

And 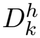 is given by (31). Now notice that in the feedforward case, both 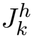 and 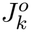 are diagonal matrices whose entries are either *β* or zero. Consequently,

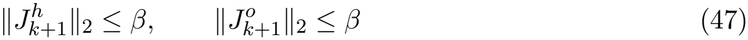

for all *k* ≥ 0. Using the above bounds, we can derive an upper bound *γ* ≥ 0 for ∥Ψ(*k, k* + *m*)∥_2_ by applying the Schur-complement criterion to the inequality *γ*^2^*I* − Ψ(*k, k* + *m*)^⊤^Ψ(*k, k* + *m*) ⪰ 0.

This leads to

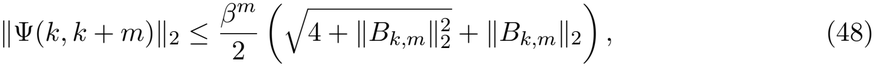

which is valid for an arbitrary surrogate derivative matrix 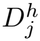.

However, notice that the commonly used surrogate derivatives considered in this paper, derived from (12) or (13), both guarantee 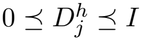. Using this fact, it follows from (46) and (47) that

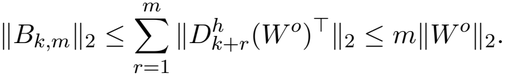

Substituting this bound into (48) gives

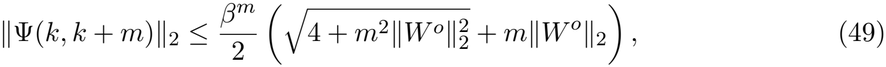

where we recall 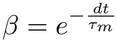.

The preceding development allows us to make strong claims about the behaviour of the costates *p*_*k*_. First, notice that for every fixed *dt >* 0, the right-hand side of (49) tends to zero exponentially fast as *m* increases, uniformly in *k*. Hence the forced costate dynamics (36) are input-to-state stable for fixed network parameters and *dt >* 0, precluding exponential growth of the homogeneous backward dynamics and associated “true” exponential exploding gradients. Second, the exponential decay of Ψ(*k, k* + *m*) does not preclude large transient excursions of the costates. Large transients in Ψ(*k, k* + *m*), which are accommodated in the upper bound (49) through the *m*-dependent factor in parenthesis, may result in large transients in the trajectory of *p*_*k*_; this can be deduced from (44).

We conclude this section by showing how such transients may occur and be magnified by decreasing the timestep *dt*. To that end, consider an interval with no spikes in either layer, at indices *k*, …, *k* + *m* − 1. In this special case, both 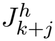 and 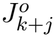 in the transition matrix (45) simplify to *βI*, and in addition (46) simplifies to

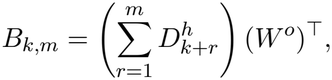

giving the exact expression

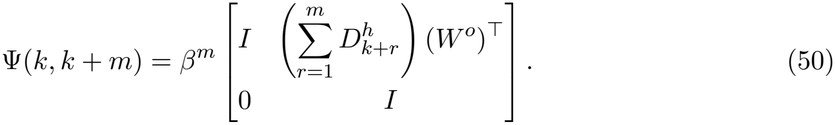

It is straightforward to show that the spectral norm of Ψ(*k, k* + *m*) in (50) is exactly

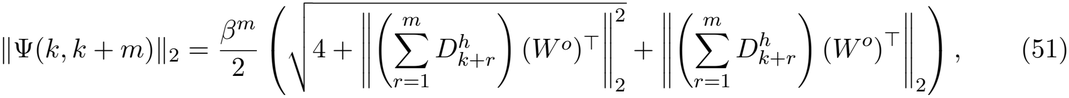

and hence, when no network spikes occur at *k*, …, *k* + *m* − 1, the upper bound (48) is attained.

Hence, we have found that a reasonably common network regime, that in which no neurons are spiking, may give rise to large transients, with the upper bound (48) on the norm of the state transition matrix being attained. Furthermore, non-negativity of 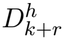 in (51) implies that, for fixed output weights, across all possible spikeless network state trajectories in a given interval, those with subthreshold hidden voltages approaching the threshold from below approach worst-case transients in Ψ(*k, k* + *m*). This makes rigorous a mechanism by which surrogate gradients may become large when there are intervals during which the network is close to spiking, but voltages have not yet crossed the threshold.

Finally, to illustrate how the integration timestep *dt* can magnify large costate transients, assume further that surrogate derivatives remain constant, so that 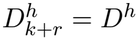 for *r* = 1, …, *m*, with *D*^*h*^ and *W* ^*o*^ independent of *dt* and *D*^*h*^(*W* ^*o*^)^⊤^≠ 0. Considering a physical duration given by *s* = *mdt*, (50) further simplifies to

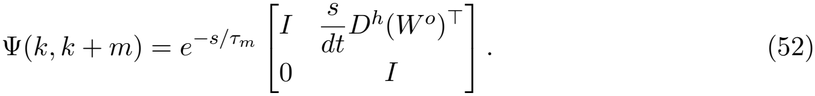

Furthermore, substituting 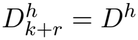 in (51) leads to the lower bound

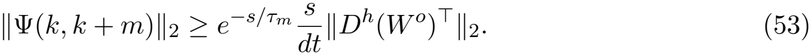

Hence the attained upper bound increases under *dt* refinement, with the envelope of the cross-layer gain peaking at *s* = *τ*_*m*_. For any fixed *dt*, the transition matrix still decays as the backward time interval increases, but its transient magnitude can become arbitrarily large as *dt* decreases.

#### G.4 Effect of *dt* on the gradients: the recurrent case

We now consider the recurrent architecture where *W*_rec_ ≠ 0. For simplicity, as before, consider an interval of *m* steps during which the hidden layer emits no spikes, and suppose that 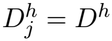 for *j* = *k*, …, *k* + *m* − 1. By (36), the output costate evolves independently of the hidden costate according to

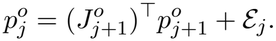

Since in the case under consideration 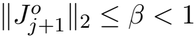, bounded classification errors still give rise to bounded output costates for every fixed *dt >* 0.

However, by (33), the hidden-layer Jacobian on this interval is now

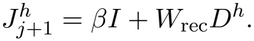

Assume that *W*_rec_*D*^*h*^ has a real eigenvalue *λ >* 1 − *β*, as may occur, for example, for a single hidden neuron with a positive recurrent weight; let *v* be a unit right eigenvector of *W*_rec_*D*^*h*^ associated with *λ*. Writing *q* = *β* + *λ* and 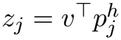, we can project the hidden costate recursion in (36) onto *v*. Unrolling the projected recursion gives

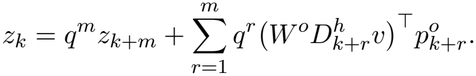

The first term describes the homogeneous hidden dynamics, so that with zero classification errors and zero terminal output costate, a perturbation *z*_*k*+*m*_ is amplified by *q*^*m*^. The second term shows that a bounded output costate at step *k* + *r* contributes to *z*_*k*_ whenever it has a nonzero projection onto 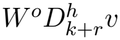, and that contribution is amplified by *q*^*r*^. Hence even when the recursion is started from the terminal condition where *z*_*N*−1_ = 0, *z*_*k*_ may still grow unbounded, exponentially fast.

To see how decreasing *dt* magnifies this effect, fix a physical duration *s* = *mdt* and take *W*_rec_ and *D*^*h*^ independent of *dt*. Since the mode of the state transition matrix associated with the unstable eigenvalue is given by *q*^*m*^ = (*β* + *λ*)^*m*^, we have

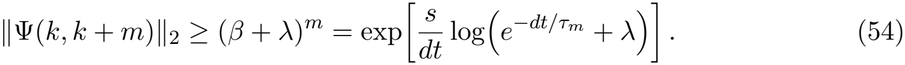

As *dt* decreases, the logarithm tends to log(1 + *λ*) *>* 0, and the gain over a fixed physical interval can grow exponentially in 1*/dt*. Output errors that excite this mode through the readout can thus produce large hidden costates, which enter the weight gradients in (40)-(42) at earlier steps with presynaptic spikes.

